# Atlas and reprogramming of DNA G-quadruplex structures during the mouse lifespan

**DOI:** 10.64898/2026.12.06.771806

**Authors:** Xin Dong, Fen Yan, Yunxiang Hou, Yuling Tan, Mingyi Xue, Xin Xin, Huihui Wang, Manman Li, Haitao Yuan, Lingling Chen, Yage Yao, Jia Guo, Yaqian Wang, Sarmir Khan, Jili Hu, Kewei Zheng, Zhimin Chen, Suhui Lou, Jiawei Xu

## Abstract

DNA G-quadruplex (G4) structures play key roles in critical biological processes such as DNA replication, genome stability, and transcription. However, our understanding of DNA G4 remodeling and the functional roles, which occurs in multiple tissues across the lifespan of mammals remains incomplete. We integrated 182 cleavage under targets and tagmentation (CUT&Tag), 80 RNA sequencing (RNA-seq), and 64 transposase-accessible chromatin with sequencing (ATAC-seq) assays with 775 Encyclopedia of DNA Elements (ENCODE) datasets from mice to construct a comprehensive, navigable map of DNA G4 (the Mouse G-quadruplex Atlas, or MG4A: https://db.genomics.cn/mg4a/). According to our research, bursts of DNA G4 occur during early tissue development in mice, but a steady state distribution occurs in postnatal life. This remodeling may be associated with the DDX5 and DHX9 helicases and TOP2B topoisomerase in mice. G4 structures in the promoters of key developmental genes are associated with transcriptional activation during development. The MG4A is freely accessible; the database will inform our understanding of the role of G4 regulation across the mammalian lifespan and provide a foundation for the treatment of G4-associated diseases.

## INTRODUCTION

DNA G-quadruplex (G4) structures, a type of noncanonical nucleic acid secondary structure, play important roles in mammalian cell differentiation and development^1^. DNA G4 structures form in guanine-rich sequences when stacks of four guanines cyclize into planar G-tetrads via Hoogsteen hydrogen bonding^1,2^. Within the genome, DNA G4 structures preferentially localize to promoter regions, telomeric and subtelomeric repetitive DNA, ribosomal DNA, and dispersed tandem repeats^3–5^. In terms of chromatin context, they colocalize with accessible chromatin^6,7^, but not with heterochromatin^8^, and their landscapes vary across cell types and disease states in association with cell-type-specific transcriptional programs^9,10^. Consistent with this genomic distribution, DNA G4 structures are preferentially enriched in genes governing cell proliferation^11^, cell cycle control^12,13^, and differentiation^1,11,14^. Although DNA G4 structures play critical roles in DNA replication^15–17^, genome instability^18,19^, and transcription^2,5,6,20–22^, dynamic changes in DNA G4 structures may also occur in multiple mammalian tissues from embryogenesis through adulthood.

Early organogenesis is a critical window of embryonic development during which extensive cell fate specification drives organ formation and embryos concurrently become highly susceptible to developmental anomalies^23–26^. The enrichment of G-motifs in tissue-specific regulatory elements suggests that G4 structures may contribute to these processes^27^. Consistent with this notion, the disruption of G4 structures in the proximal promoters of zebrafish *col2a1*, *fzd5*, and *nog3* reproduces knockout-like defects in body length and in the notochord, eye, and pharyngeal cartilage^28^. Together, these findings provide experimental support for a role of promoter G4 structures in vertebrate organogenesis.

DNA G4 structures exhibit reversible folding dynamics^29^ that are regulated by G4-resolving helicases (e.g., DHX36^30^, DDX5^31^, and DHX9^32,33^) and DNA topoisomerase 2B^34^. For example, *Dhx36* deletion in mice causes cardiac defects^35,36^, embryonic lethality^35^, and defects in hematopoiesis, reproduction, and muscle regeneration^37–39^. Previous investigations have also indicated that G4 structures regulate muscle formation and differentiation in chicken embryos^14^. However, existing studies on G4 structures have been largely confined to cell lines or single tissues. Our understanding of the crucial roles of G4 structures in early embryogenesis and tissue and organ development, as well as how their functional roles change across the mammalian lifespan, remains unclear.

Thus, the goals of this study were to create a DNA G4 database that encompasses multiple tissues and developmental stages and to identify changes in G4 regulation during the lifespan of mice. Current DNA G4 sequencing techniques include conditional antibody-based chromatin immunoprecipitation (ChIP-seq) and G4 cleavage under targets and tagmentation (CUT&Tag)^7,8^. In particular, G4 CUT&Tag eliminates formaldehyde cross-linking and sonication, accommodates low cell inputs, and employs pAG-Tn5 for in situ antibody binding and fragmentation, which enables the detection of G4 structures with higher true-positive rates^6,8^. To construct the first DNA G4 atlas, we therefore applied G4 CUT&Tag 11 types of tissues from mice (forebrain, midbrain, hindbrain, heart, liver, kidney, stomach, lung, intestine, craniofacial region, and limb tissues) across 11 developmental stages (embryonic day (E) 10.5 to E16.5, postnatal day (P) 0, and 3 months, 12 months, and 18 months of age). By integrating G4 CUT&Tag, assays for transposable-accessible chromatin (ATAC-seq), RNA sequencing (RNA-seq), and ChIP-seq data on four histone modifications, we compiled the first high-resolution developmental roadmap of DNA G4 structures in mice (the Mouse G-quadruplex Atlas, or MG4A: https://db.genomics.cn/mg4a/), which provides a resource for studying G4-associated developmental defects and aging. Across tissues, DNA G4 signals showed stage-specific peaks during development, followed by a relatively stable overall distribution after birth. Promoter G4 changes were associated with chromatin accessibility, active histone marks and the expression of key developmental genes. Moreover, the reprogramming of DNA G4 structures in mammals may be associated with the DDX5 and DHX9 helicases and the TOP2B topoisomerase, offering insight into the function of G4 in birth defects and senescence in mammals. Overall, the MG4A provides valuable insight into developmental epigenetic regulatory mechanisms and will be a useful resource for future studies of G4-associated diseases.

## Results

### DNA G4 atlas of multiple tissue types and developmental stages in mice

To investigate the roles of G4 structures across the mouse lifespan, we therefore collected 11 types of tissue (forebrain, midbrain, hindbrain, and craniofacial tissue from the ectoderm; limb, heart, and kidney tissue from the mesoderm; and lung, liver, stomach, and intestinal tissue from the endoderm) at closely spaced intervals from E10.5 to birth and then at postnatal months 3, 12, and 18. At the fetal and P0 stages, we dissected multiple tissue samples from multiple litters; at the adult and aging stages, 2–3 mice were selected (Fig. 1a, Methods and Supplementary Tables 1 and 2).

**Fig. 1.**
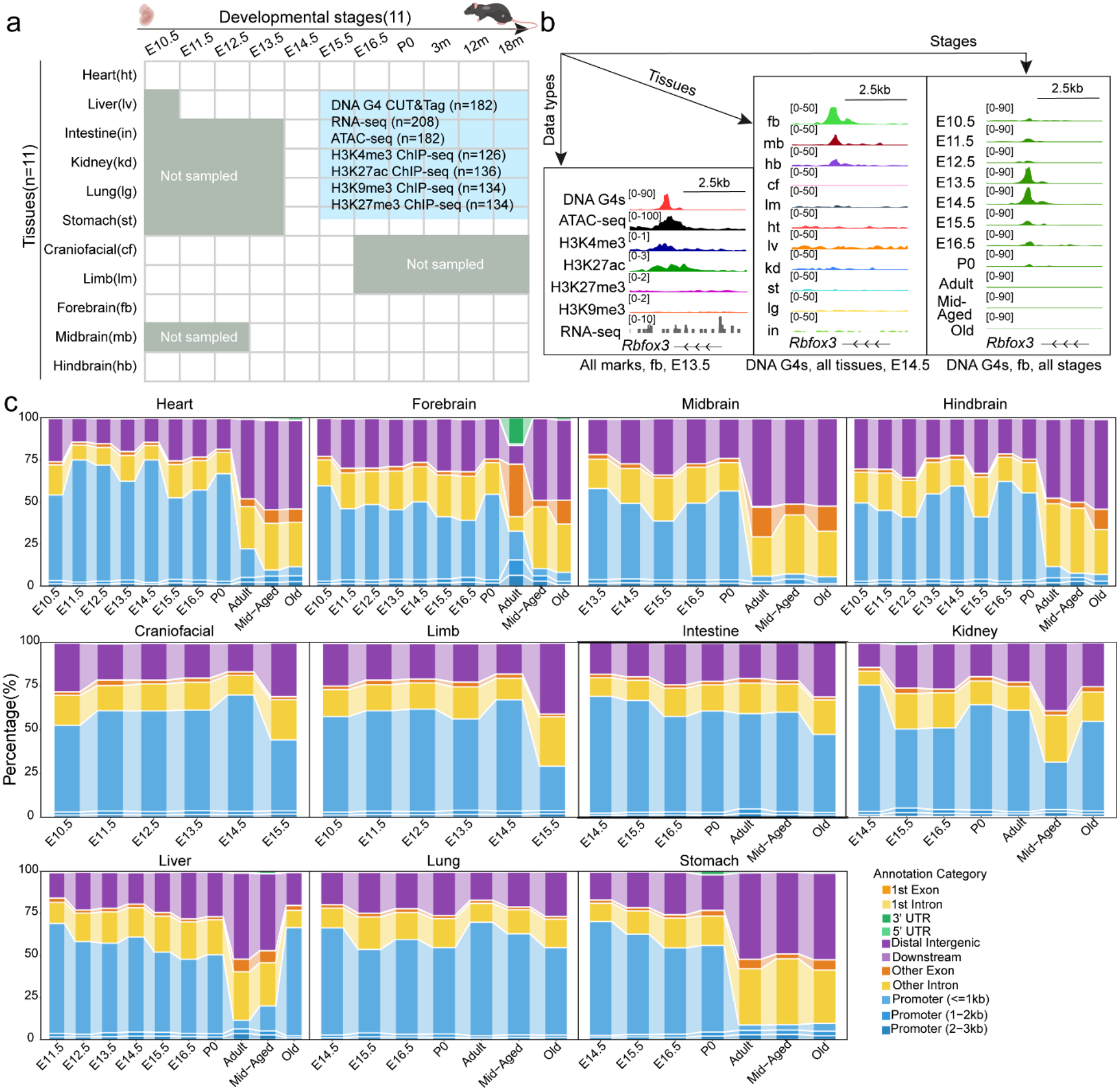
DNA G4 atlas of multiple tissue types and developmental stages in mice. a, Experimental design. b, Three major axes of the data series: data types, tissues, and developmental stages (chr11:118,743,180-118747,813; mm10). Horizontal scale 0-30 for narrow marks (DNA G4, H3K4me3, H3K27ac),0-10 for broadmarks (H3K27me3, H3K9me3) and ATAC-seq. **c**, Annotation of DNA G4 peaks with different functional genomic features as defined during the development of multi-tissues.

We performed a pilot G4 CUT&Tag experiment in 293T cells using a G4-specific antibody (BG4)^8^ to validate the robustness of our methodology. This pilot experiment captured a comparable number of G4 peaks to a published dataset (SRR29433401)^40^ and produced highly correlated signal tracks and concordant peak profiles at representative loci (Extended Data Fig. 1a–c). To confirm the validity of the captured G4 peaks, we compared spike-in-normalized and non-normalized G4 CUT&Tag tracks in E13.5 mouse tissues. Normalization had negligible effects on G4 signal intensities at representative loci (*Gbx2*, *Gata4*, and *Foxg1*) and across large genomic intervals (e.g., chr13:11,925,532–16,570,366) (Extended Data Fig. 1d,e; Supplementary Table 3).

G4 CUT&Tag signals were highly reproducible between biological replicates from the same tissue and stage, and correlations declined progressively across stages and tissues (Extended Data Fig. 2a). *K*-means clustering grouped G4 sites into eight clusters based on their signal patterns across different tissues and developmental stages. The clusters exhibited distinct signal distribution patterns, suggesting that different G4 site subgroups exhibit tissue-specific or developmental stage-specific characteristics (Extended Data Fig. 2b). Hierarchical clustering revealed a high degree of consistency among biological replicates within the same tissue, which confirmed the quality of the data. Notably, the forebrain, midbrain, and hindbrain formed a distinct subcluster that reflected greater similarity among regions within the brain (Extended Data Fig. 2c). These findings demonstrated that DNA G4 CUT&Tag peaks exhibit both tissue and stage specificity. For example, *Rbfox3* exhibited brain-specific and developmental stage-specific (E13.5 forebrain) G4 enrichment coupled with an accessible transcription start site (TSS) enriched for active regulatory marks (H3K27ac, H3K4me3, and ATAC-seq) but not for repressive marks (H3K27me3 and H3K9me3) (Fig. 1b).

Detailed quality control analyses were performed using E12.5 data (Supplementary Table 4). G4 CUT&Tag replicates were strongly correlated across the six E12.5 mouse tissues (Extended Data Fig. 3a). We further compared G4 CUT&Tag signals with those of IgG and no-antibody (NA) controls across the TSS ± 3 kb window and found that both controls exhibited negligible signals in this region (Extended Data Fig. 3b). The fraction of strict canonical potential G-quadruplex sequence (PQS) positive peaks was markedly greater in the G4 CUT&Tag group than in the IgG and NA control groups (Extended Data Fig. 3c). We then performed motif enrichment analyses using the IgG peaks and the G4 peaks as mutual backgrounds. When IgG peaks were used as the background, the top two enriched motifs in G4 peaks across E12.5 tissues were canonical G-rich sequences; conversely, no discernible sequence patterns were recovered from IgG peaks when G4 peaks served as the background (Extended Data Fig. 3d, e). Overall, CUT&Tag assays enabled robust and specific genome-wide mapping of DNA G4 structures (Supplementary Tables 3–5). G4 peaks were most enriched in promoters, and their promoter occupancy decreased in all tissues with increasing age, except in the kidney and liver (Fig. 1c). These findings indicate key roles of G4 in early embryonic development.

### Transient bursts of DNA G4 structures during early development decline to a steady state in postnatal life

To explore the dynamic changes in DNA G4 structures across mouse tissue development, we quantified DNA G4 peaks in 11 types of tissues across 11 embryonic and postnatal developmental stages (E10.5–E16.5, P0, and 3, 12, and 18 months of age), which produced from 107 to 14,914 peaks per sample (Fig. 2a). Following normalization to chromosome length, chromosomes 11, 17, and 19 presented the highest DNA G4 densities (Extended Data Fig. 4a).

**Fig. 2.**
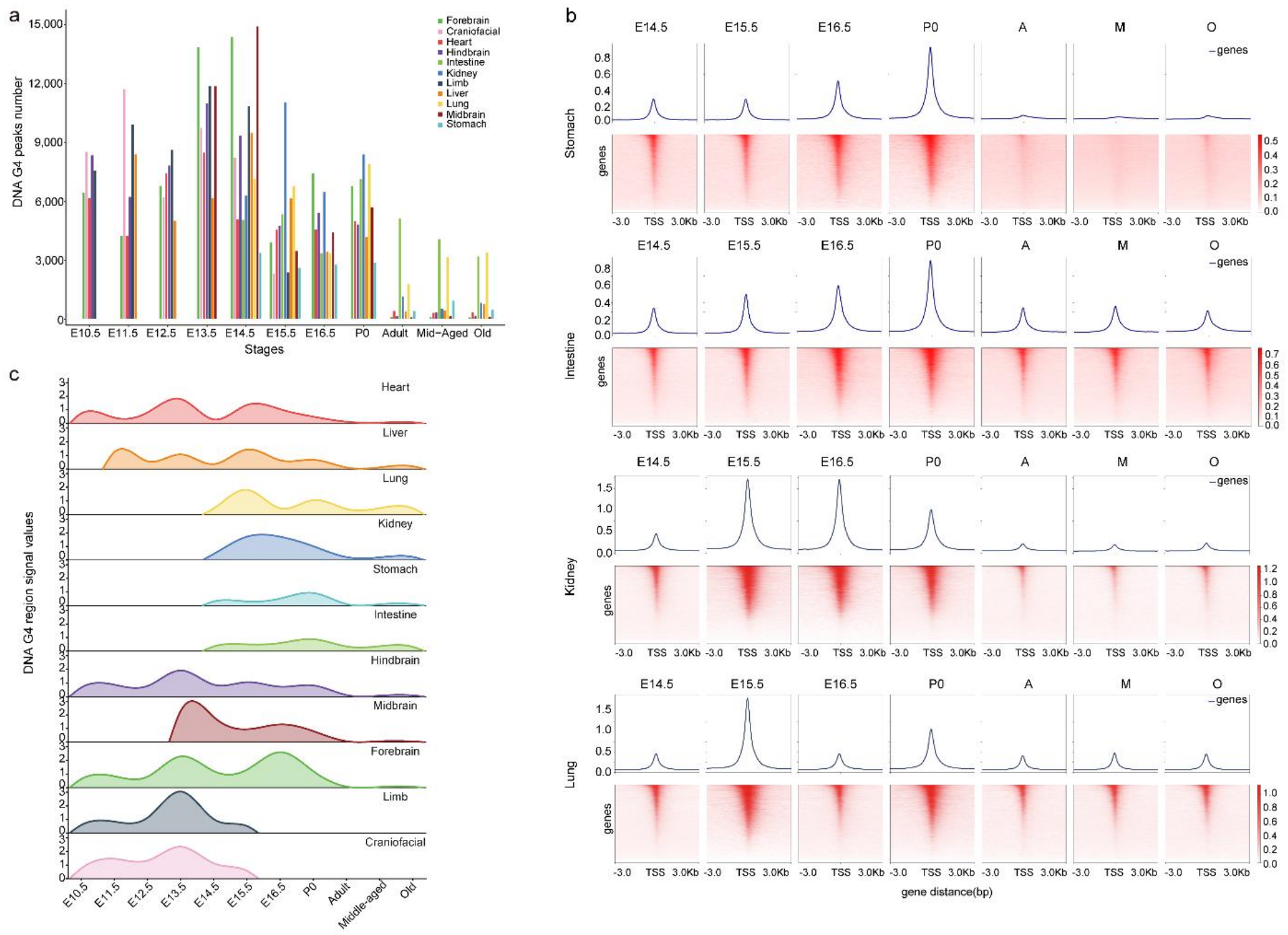
Transient bursts of DNA G4 structures during early development decline to a steady state in postnatal life. **a**, Number of G4 CUT&Tag peaks for each stage of multi-tissues. **b**, DNA G4 signal profiles around transcription start sites (TSSs; ±3 kb) in the mouse stomach, intestine, kidney, and lung across developmental stages. **c**, Fitted trend curves of DNA G4 signal at transcription start sites across mouse tissues and developmental stages.

As an orthogonal validation, the results of BG4 immunohistochemical staining largely recapitulated the stage-dependent trends observed from G4 CUT&Tag (Extended Data Fig. 4b). Furthermore, DNA G4 signals within 3 kb of a TSS displayed developmental stage- and germ layer-specific enrichment patterns (Fig. 2b and Extended Data Fig. 5). Enrichment peaked at E13.5 in ectoderm-derived tissues (tissue from the forebrain, midbrain, hindbrain, and craniofacial region) and in mesoderm-derived limb and heart tissues. The peak shifted to E15.5 in mesoderm-derived kidney and endoderm-derived lung and liver tissues and to P0 in the endoderm-derived stomach and intestinal tissues. In conclusion, the fitted curves illustrate that G4 signal intensities in all the tissues peaked at the mid-embryonic stage (E13.5–E16.5) and P0, then decreased to 3 months of age (adulthood) and plateaued at 12 and 18 months of age (middle and old age) (Fig. 2c).

### DNA G4 structures occupy open chromatin and track chromatin dynamics during mouse development

The transient bursts of DNA G4 structures during embryonic development and their postnatal stabilization prompted us to examine their interactions with chromatin accessibility, histone modifications, and gene expression. First, we integrated G4 CUT&Tag data with matched ATAC-seq profiles. Across developmental stages, more ATAC-seq peaks than G4 peaks were consistently detected (Extended Data Fig. 6a), yet 40–70% of the latter (which rose above 50% in craniofacial, limb, and heart tissues) directly overlapped with an accessible site in the promoter region (Fig. 3a). Genome-wide Pearson correlation analysis showed positive associations between G4 and ATAC-seq signals (median Pearson *r* = 0.747, Extended Data Fig. 6b and Supplementary Table 6), consistent with their clear colocalization in genome browser tracks (Extended Data Fig. 6c); after quantile normalization, mean-signal correlations reached *r* ≥ 0.73 in both promoter and non-promoter regions (Fig. 3b, Extended Data Fig. 6d). Heatmaps of genes codetected by DNA G4 CUT&Tag and ATAC-seq at promoters further corroborated this colocalization (Extended Data Fig. 6e). Together, consistent with previous reports, these analyses indicate that DNA G4 peaks predominantly reside in open chromatin and are positively correlated with chromatin accessibility. Genes annotated from the overlap between adjacent-stage differential promoter DNA G4 peaks and adjacent-stage differential ATAC-seq peaks were enriched in aorta development, forebrain neuron differentiation, epigenetic regulation of gene expression, embryonic organ morphogenesis, positive regulation of transcription initiation by RNA polymerase II, positive regulation of DNA-templated transcription initiation, and ATP-dependent chromatin remodeling (Extended Data Figs. 7a, b and 8a, b).

**Fig. 3.**
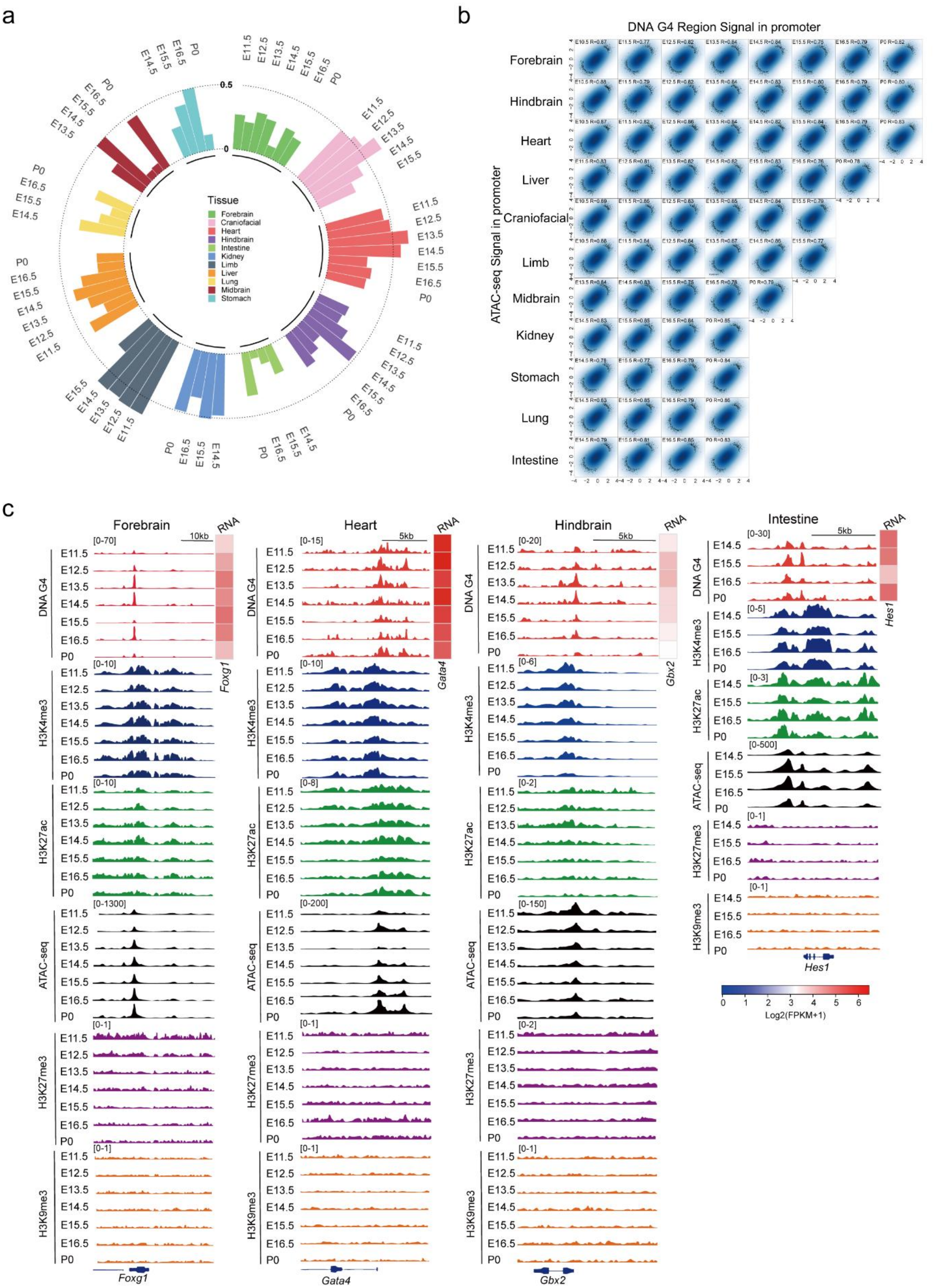
DNA G4 structures occupy open chromatin and track chromatin dynamics during mouse development. **a**, Percentage of G4 CUT&Tag peaks overlapping matched ATAC-seq peaks by ≥1 bp, averaged per stage–tissue condition. **b**, Scatter plot showing the correlation between DNA G4 gene signals in promoter and ATAC-seq gene signals during the development of multiple tissues in mice. **c**, G4 CUT&Tag peaks (red) were called from two biological replicates of C57BL/6 mouse forebrain, heart, hindbrain and intestine (merged tracks shown). Corresponding enrichment signals for four histone modifications (H3K4me3, H3K27ac, H3K9me3 and H3K27me3) and ATAC-seq (black) are displayed below the G4 track for tissue-specific developmental genes.

To investigate the relationship between DNA G4 structures and key epigenetic markers, we profiled the active markers H3K4me3 and H3K27ac^41^ and the repressive markers H3K27me3^42^ and H3K9me3^43^ and compared ATAC-seq alongside G4 CUT&Tag peaks across all tissue types and developmental stages. Samples clustered primarily by chromatin mark or DNA G4, followed by tissue and developmental stage; G4 peaks preferentially overlapped active rather than repressive histone marks, and H3K4me3–H3K27ac showed the strongest correlation among the histone-mark pairs (Extended Data Fig. 9a–c and Supplementary Table 7). This association held at every level examined: G4 colocalized with H3K4me3 and H3K27ac around TSSs (Extended Data Figs. 9d, 10 and 11a), preferentially occupied H3K4me3/H3K27ac-marked active promoter and enhancer states in the ChromHMM annotation, and covaried with active marker and ATAC-seq signals across stages at representative developmental loci and in the top 50 shared genes (Fig. 3c, Extended Data Figs. 11b, c and 12a–k). Together, these data indicate that DNA G4 formation during organ development is associated with transcriptionally active chromatin states.

To identify DNA G4 structures with active and repressive histone modification relationships at genes with established developmental functions, we selected one representative locus per tissue type that was known to govern organogenesis or tissue maturation of the corresponding organ. For example, *Gata4* (heart development and congenital heart disease)^44^, *Hoxd13* (distal limb morphogenesis)^45^, *Six2* (nephron progenitor maintenance)^46,47^ and *Foxg1* (forebrain development and microcephaly)^48^ were selected (Fig. 3c and Extended Data Fig. 11c full annotations in Supplementary Table 8). At each locus, G4 enrichment closely tracked the developmental window of the corresponding tissue, and the accompanying RNA-seq heatmaps revealed that stage-resolved G4 dynamics paralleled gene expression levels, which supports a positive association between promoter G4 formation and transcriptional activity.

To link promoter G4 dynamics to transcription, we analyzed the G4 CUT&Tag and the RNA-seq datasets together. To evaluate the quality of the RNA-seq data, pairwise Pearson correlation analysis was performed across all samples, revealing the highest correlations among the forebrain, midbrain, hindbrain, craniofacial region, and limb tissues and weaker correlations in the remaining six tissues; within each tissue, the correlations were stronger at the embryonic and P0 stages than at 3, 12, or 18 months of age (Extended Data Fig. 13a). Volcano plots of differential promoter G4 peaks between adjacent stages revealed relatively few differential peaks across most transitions, with significant remodeling concentrated in specific developmental windows (Fig. 4a), suggesting that G4 structures remodeling occurs primarily during embryonic development. Notably, the differential G4 peaks were detected at the promoters of developmental regulators of the corresponding tissue—including *Foxg1*^48^ in the E12.5–E13.5 forebrain comparison (Fig. 4a and Supplementary Table 9)—suggesting that stage-specific G4 structures remodeling may be associated with transcriptional programs underlying organogenesis. Genes whose promoters exhibited differential G4 peaks also showed significant expression changes across adjacent stages in all 11 tissues types (Fig. 4b). Next, we annotated genes associated with differential G4 CUT&Tag peaks in promoter regions. These genes were enriched mainly in pathways such as positive regulation of DNA metabolic processes, regulation of mRNA metabolic processes, RNA polymerase II-specific DNA-binding transcription factor binding and autophagy (Extended Data Fig. 13b). In parallel, analysis of non-promoter G4 peaks and their associated genes revealed broadly similar patterns, while the differences were more pronounced in promoter regions (Extended Data Figs. 14a–c). Finally, Mfuzz clustering of the integrated G4 and RNA-seq data revealed that changes in promoter G4 signaling between adjacent stages generally paralleled changes in the expression of the associated genes; these genes were enriched mainly in pathways related to positive regulation of DNA metabolic processes, regulation of mRNA metabolic processes, RNA polymerase II-specific DNA-binding transcription factor binding, and autophagy (Fig. 4c and Extended Data Figs. 15–18). Overall, these results demonstrated that stage-specific G4 structures remodeling was coupled to organogenesis transcriptional programs.

**Fig. 4.**
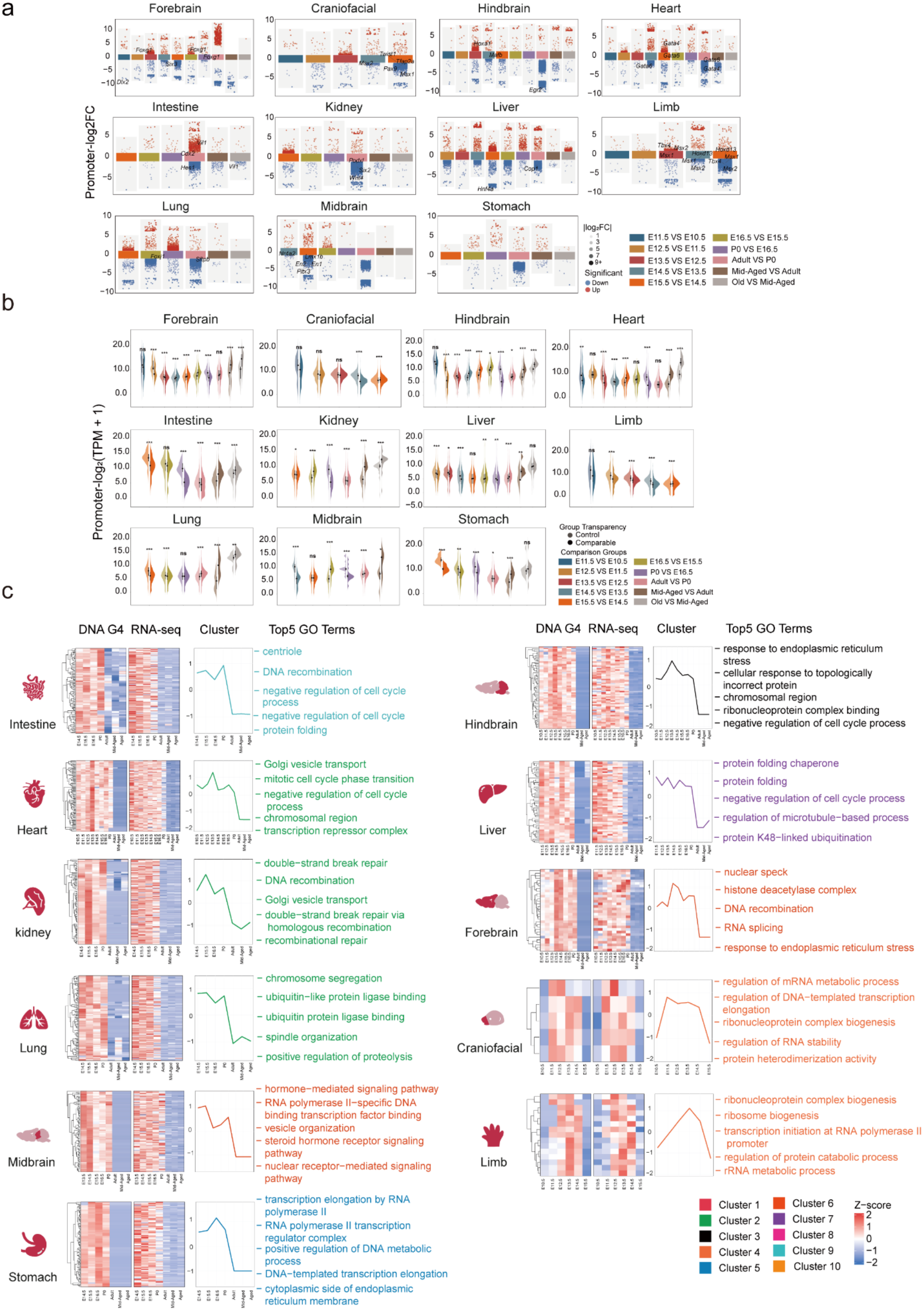
DNA G4 structures contribute to the spatiotemporal expression of genes during mouse embryonic development. **a**, Volcano plot of DNA G4 differences in the promoter regions of adjacent stages of each tissue. **b**, Violin plot of differential expression of DNA G4 in the promoter regions of adjacent stages of each tissue. **c**, Heatmaps of genes shared by DNA G4 CUT&Tag and RNA-seq across different developmental stages of 11 tissues, along with the top 5 GO Terms in promoter.

### MG4A: The interactive mouse DNA G4 atlas

To maximize the utility of the MG4A, we identified promoter DNA G4 that colocalized with H3K4me3, H3K27ac, and ATAC-seq peaks, profiled the expression of their associated genes, and compiled these integrated datasets to form an open and interactive resource. The MG4A may be used for visualizing and analyzing genome-wide DNA G4 structures across mouse organs from embryonic through postnatal development and aging and for investigating the relationships among G4 structures, epigenetic markers, and gene expression across the lifespan (Fig. 5a). The MG4A is freely accessible without registration and will be updated as new tissue, stage, and perturbation datasets become available.

**Fig. 5.**
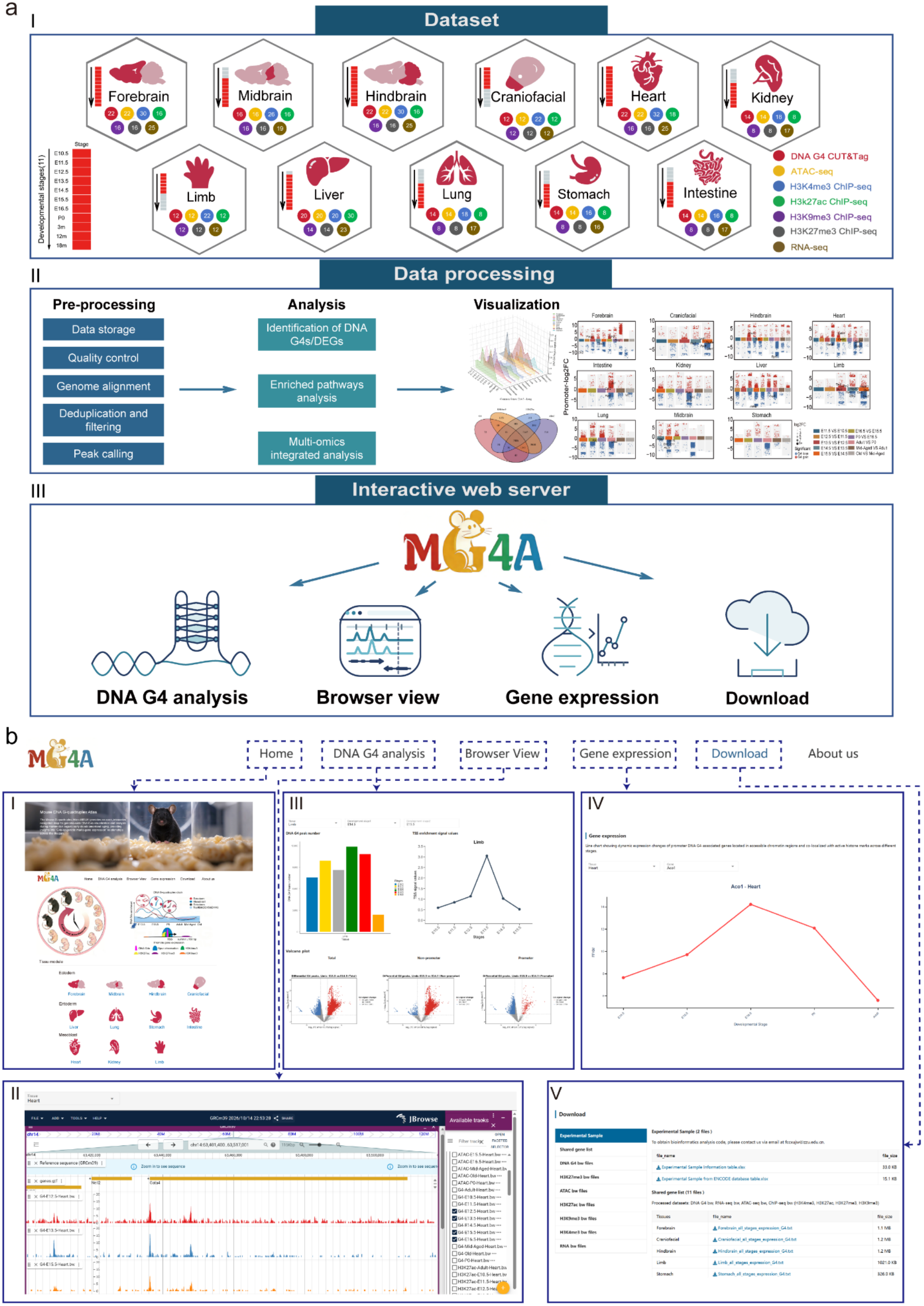
MG4A: The interactive mouse DNA G4 atlas. **a**, Overview of MG4A. (I) Statistics of datasets in MG4A, which contains 182 CUT&Tag, 182 ATAC-seq, 126 H3K4me3 ChIP-seq, 136 H3K27ac ChIP-seq, 134 H3K9me3 ChIP-seq, 134 H3K27me3 ChIP-seq, and 208 RNA-seq datasets spanning 11 developmental stages and 11 tissues. (II) Schematic workflow illustrating the construction of MG4A, comprising data pre-processing, analysis, and visualization. (III) The modular framework of MG4A. **b**, Overview of the MG4A interface and functional modules. The MG4A platform consists of five main modules: (I) Home, (II) DNA G4 analysis, (III) Browser view, (IV) Gene expression, and (V) Download.

The MG4A is organized into five interconnected modules (Fig. 5b). The “Tissue module” arranges all the datasets according to germ layer and organ, which enables direct navigation to any tissue–stage combination; selecting a tissue displays its sample information across stages, and the “Detail” button provides the genes shared at that tissue stage. For each tissue, the “DNA G4 analysis” module presents bar charts of G4 peaks across stages, TSS enrichment profiles, volcano plots of differential G4 peaks between adjacent stages, and the top 20 enriched pathways. The “Browser view” module provides a gene-centric genome browser in which DNA G4 peaks may be visualized alongside chromatin accessibility, histone modification, and RNA-seq tracks at any locus across tissues and stages. For example, querying the cardiac developmental regulator *Gata4*^44^ in the browser view would return the stage-resolved G4 dynamics described above (promoter G4 signals peaking at E13.5 in the heart, alongside chromatin accessibility and transcription results), which illustrates how the MG4A will enable rapid screening of genes whose promoter harbors DNA G4 structures, clarify the role of a gene in organogenesis, and highlight potential targets for birth defect prevention. The “Gene expression” module displays the stage-resolved expression levels of shared genes. Finally, the “Download” module provides all bigWig files and shared gene lists.

### DDX5, DHX9, and TOP2B may contribute to the remodeling of DNA G4 structures

To further investigate the regulatory factors that dictate DNA G4 structures dynamics throughout murine ontogeny. First, TOP2B immunohistochemistry was performed, which revealed a negative correlation between TOP2B and DNA G4 levels (Figs. 6a–c and Extended Data Fig. 19a). To investigate the role of TOP2B in the remodeling of DNA G4 structures, we challenged 293T cells with the highly selective TOP2B inhibitor Topobexin^49^ and validated the observed effects. The results of the Cell Counting Kit-8 (CCK-8) assays showed no significant reduction in cell viability of 293T cells treated at concentrations 5 μM of Topobexin for 6h (Extended Data Fig. 19b, c).

**Fig. 6.**
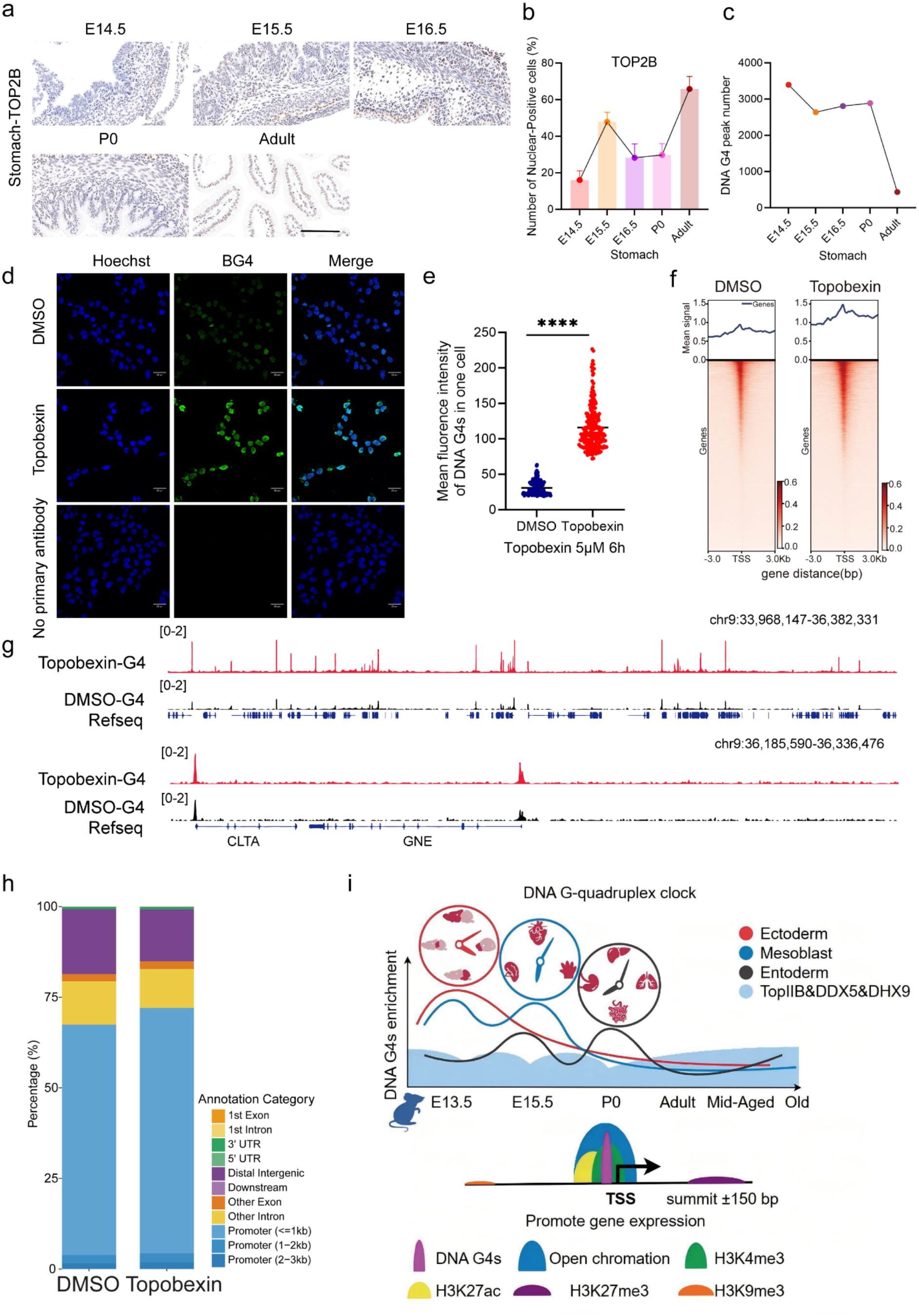
TOP2B may contribute to the remodeling of DNA G4 structures. **a**, Immunohistochemical (IHC) analysis of the stomach of mice stained with TOP2B (scale bars, 100 μm). **b**, Statistical chart of the Number of Nuclear-Positive cells in stomach of mice at five stages (E14.5, E15.5, E16.5, P0 and Adult). **c**, Statistical chart of the Number of DNA G4 CUT&Tag peaks in stomach of mice at five stages (E14.5, E15.5, E16.5, P0 and Adult). **d**, Representative immunofluorescence images of 293T cells treated with DMSO (vehicle control) or 5 μM Topobexin for 6 h. Nuclei were counterstained with Hoechst (blue), and DNA G4 were detected using the BG4 antibody (green); merged images are shown in the right column. A no-primary-antibody control was included to assess nonspecific background fluorescence. Scale bars, 20 μm. **e**, Quantification of the mean nuclear BG4 fluorescence intensity in DMSO- and Topobexin-treated cells. Each dot represents one nucleus, and horizontal lines indicate the mean; *n* = 200 nuclei per group. Statistical significance was assessed using a two-tailed unpaired Student’s t-test; \*\*\*\**P* < 0.0001. **f**, Heatmap of DMSO and Topobexin group at the TSS ± 3 kb regions. **g**, Distribution of DNA G4 CUT&Tag peaks in genomic regions of DMSO and Topobexin group. **h**, Genomic tracks comparing DNA G4 CUT&Tag peaks of DMSO and Topobexin group. **i**, The clock model of DNA G4.

Next, we performed immunofluorescence staining with the G4-selective antibody BG4 in 293T cells treated with 5 μM Topobexin for 6 h. Compared with DMSO-treated control cells, Topobexin-treated cells presented greater nuclear G4 mean fluorescence signal intensity, which indicated that TOP2B inhibition promoted G4 accumulation (Fig. 6d, e). To validate this finding across the genome, we performed G4 CUT&Tag using BG4. Consistent with the immunofluorescence results, Topobexin treatment increased G4 enrichment within ±3 kb of TSSs (Fig. 6f) and at representative genomic loci (Fig. 6g). The newly emerged G4 peaks were located predominantly at promoter regions (Fig. 6h). Together, these results demonstrate that TOP2B inhibition promoted G4 formation and that TOP2B modulated the DNA G4 landscape across multiple tissues and developmental stages in mice.

Several helicases, including DDX5^31^ and DHX9^32,33^, have been reported to resolve G4 structures. Consistent with these findings, our RNA-seq data revealed a negative correlation between global DNA G4 abundance and the transcript levels of *Ddx5* and *Dhx9* across tissues and developmental stages in mice (Extended Data Fig. 20a and Supplementary Table 10). To test whether these helicases contributed to stage-specific DNA G4 remodeling, we performed immunohistochemistry for DDX5 and DHX9 in multiple types of mouse tissues from 4–6 developmental stages. Quantitative analysis revealed that DDX5 and DHX9 protein levels were negatively correlated with global DNA G4 abundance (Extended Data Fig. 20b, c), which is consistent with these helicases having a role in the resolution of genomic G4 structures. Overall, the stage-specific accumulation of DNA G4 structures was associated with reduced TOP2B activity and decreased levels of the G4 helicases DDX5 and DHX9.

## DISCUSSION

Despite their potential importance in cell differentiation and development^1^, investigation of the roles of DNA G4 structures has previously been limited to particular tissues^50,51^ or developmental stages^28^. In this study, we constructed a DNA G4 atlas spanning 11 tissues derived from three germ layers and 11 developmental stages across the mouse lifespan, and the integration of these datasets revealed tissue- and stage-specific G4 bursts during early development that declined to a steady state in postnatal life. The MG4A is the first database of its kind and fills a critical gap in our ability to track the dynamics of DNA G4 structures and investigate epigenetic regulatory mechanisms. The MG4A will provide an important foundation for future studies of G4-associated diseases.

Across tissues, G4 enrichment coincided with development and functional maturation: at E13.5, G4 enrichment occurred in the forebrain, midbrain, hindbrain, craniofacial region, limb, and heart tissues and spanned neural tube segmentation^52^, cartilage ossification^53^, and cardiac septum formation^54^; at E15.5, G4 enrichment occurred in the lung (alveolar stage^55^), kidney (nephron segment specification^56^), and liver (hematopoietic–metabolic switch^57^) tissues; and at P0, G4 enrichment occurred in the stomach and intestinal epithelial tissues, which undergo rapid terminal differentiation within 24 h of birth^58,59^. These peaks coincided with the activation of key developmental regulators (e.g., *Lmx1b*^60^, *Tbx5*^61,62^, and *Tbx4*^63^ in the limb tissue and *Hoxa1*^64^ in the hindbrain tissue). Following this developmental remodeling, DNA G4 signals declined to a steady state. This stabilization probably reflects the progressive decrease in accessible, transcriptionally active chromatin that occurs as tissues complete differentiation^1,7,65^, reduced replication-coupled G4 turnover in postmitotic adult tissues^66,67^, and the activity of G4-resolving factors such as DDX5, DHX9, and TOP2B^31–34^; however, this tissue-level stabilization does not exclude G4 accumulation at specific loci during aging. Whether G4 accumulate during aging likely related to the activity of specific helicase^68^, tissue, and genomic locus involved, as suggested by the G4 upregulation we observed specifically in the hindbrain, liver, and kidney of 18-month-old mice (Fig. 4a). These findings thus demonstrate the critical roles of G4 in regulating animal development, but the specific mechanisms involved require further investigation.

Consistent with previous reports^6,8,69,70^, G4 colocalized with active histone marks (H3K4me3 and H3K27ac) but were exclude repressive marks (H3K9me3 and H3K27me3) during mouse development, indicating their preferential association with transcriptionally permissive chromatin. Although G4 have been reported to exert bidirectional effects on transcription^71,72^, including transcriptional repression in some contexts^73,74^, we found that positive correlations between G4 dynamics and gene expression were more prevalent and pronounced at promoters. By contrast, changes in non-promoter G4 did not always track the expression of their nearest genes. These G4 structures may act through distal regulatory elements^75,76^, be associated with poised enhancers^6^, or be involved in DNA replication^77,78^ and genome stability^79^—possibilities that cannot be resolved by nearest-gene assignment and bulk RNA-seq alone.

Several limitations may impact the findings of this study. First, bulk sequencing provides only tissue-averaged G4 profiles, which limits our ability to resolve cell type-specific dynamics. Second, tissue availability precluded the analysis of developmental stages prior to E10.5 or the assessment of sex differences. Third, mechanical disruption and enzymatic digestion during tissue dissociation may perturb labile G4 conformations^80^. Consequently, G4 CUT&Tag may preferentially detect stable G4 structures and underrepresent transient G4 structures and their dynamics in intact tissues. Fourth, although spike-in validation and spike-in-free estimation indicated minimal normalization effects at the standardized 400,000 cells input, a lack of per-sample spike-in controls limits absolute cross-sample quantification. Despite these limitations, the MG4A will play an important role in future investigations of DNA G4 dynamics in mice, and the MG4A will continue to be updated as new tissue, developmental stage, and perturbation datasets become available.

By using our high-resolution database of DNA G4 structures, we were able to identify dynamic changes in these structures across the mouse lifespan and to develop a “G4 clock” model, in which promoter G4 structures located in open chromatin and marked by H3K4me3 and H3K27ac promote the transcription of associated genes, thereby driving organogenesis and functional maturation (Fig. 6i). Our findings fill a critical gap in our understanding of the roles of DNA G4 structures during mammalian development. In the future, the integration of single-cell G4 sequencing and other emerging methodologies, with additional omics data from development and disease models will improve the navigability of the MG4A and our ability to investigate G4 functions. Overall, our findings support that DNA G4 structures play a critical role in the regulation of gene expression, offer novel insights into the epigenetic regulatory network, and provide a foundation for the targeted development of G4 stabilizers or helicase inhibitors to correct congenital developmental defects, achieve tissue regeneration.

## METHODS

### Cell lines and culture

Human embryonic kidney 293T (HEK293T) cells (Procell Life Science & Technology Co., Ltd., CL-0005) were identified and authenticated by the purchasing institution. Cells were cultured in Dulbecco’s modified Eagle’s medium (DMEM High Glucose, Proteintech, Cat No. PM00031) supplemented with 10% heat-inactivated fetal bovine serum (FBS, Gibco, A5670201) and 1% penicillin/streptomycin (Solarbio, Cat: P1400). at 37 °C in 5% CO_2_.

### Tissue collection

All animal experiments were reviewed and approved by the Institutional Animal Care and Use Committee of the First Affiliated Hospital of Zhengzhou University (2024-KY-0509–002). The development of mice from E10.5 to adulthood was performed using C57BL/6N strain *Mus musculus* animals. 12m and 18m mice were generated on a C57BL/6J genetic background. All C57BL/6 mice were obtained from Charles River Laboratories Company (Beijing, China). Tissue collection was performed strictly following the step-by-step protocol described previously^81^, which can be found on the ENCODE project website (https://www.encodeproject.org/documents/631aa21c-8e48-467e-8cac-d40c875b3913/@@download/attachment/StandardTissueExcisionProtocol_02132017.pdf).

Wild-type C57BL/6 males and females were paired according to a rigorously timed breeding paradigm. Conceptuses whose morphological features deviated from the Theiler-stage criteria were excluded to ensure developmental synchrony. To preclude post-mortem degradation, only one litter of embryos or a single P0 pup was processed per session; all dissections were performed on a 0 °C dissecting stage. Collection tubes pre–chilled on ice were dedicated to each anatomical structure, and tissues from multiple littermates were pooled into these tubes to minimize interindividual variance. A minimum of two independent biological replicates, defined as tubes derived from distinct litters, were generated for every tissue-stage combination. Owing to the absence of experimental interventions or control cohorts, investigator blinding was not implemented during tissue harvesting.

### Immunohistochemical and immunofluorescence staining

Immunohistochemistry: After deparaffinization, rehydration, antigen retrieval and blocking of endogenous peroxidase activity, sections designated for BG4 staining were treated with DNase-free RNase A (50 μg/ml) for 1 h at 37 °C to reduce RNA G4-associated signals. After washing, sections were blocked with 3% bovine serum albumin (LEAGENE, Beijing, China) for 30 min at room temperature. Separate sections were then incubated overnight at 4 °C with one of the following primary antibodies: anti-DNA/RNA G-quadruplex (BG4; Ab00174-24.1; 1:500; Absolute Antibody), anti-Topo IIβ (F6T3T; 1:500; Servicebio), anti-DDX5 (GB112552-50; 1:500; Servicebio) or anti-DHX9 (GB114092-50; 1:1,000; Servicebio). As a negative control for BG4 immunohistochemistry, E15.5 mouse midbrain sections were processed using the same protocol, except that the BG4 primary antibody was omitted. After washing, sections were incubated for 50 min at room temperature with horseradish peroxidase (HRP)-conjugated secondary antibodies selected according to the host species and format of each primary antibody. Immunostaining was developed with 3,3′-diaminobenzidine (DAB), followed by counterstaining with haematoxylin, dehydration and mounting. Slides were scanned using a bright-field scanning system (LG-S80; Servicebio), and brown–yellow positive staining was evaluated.

For immunofluorescence staining of G4 structures, 293T cells were treated with 5 μM Topobexin (HY-174374; MCE) for 6 h, fixed with 4% paraformaldehyde and then permeabilized with 0.5% Triton X-100 for 30 min. To reduce signals arising from RNA G4 structures, cells were treated with DNase-free RNase A (50 μg/ml) for 1 h at 37 °C. After blocking with 5% bovine serum albumin (BSA) for 1 h, cells were incubated overnight at 4 °C with BG4 primary antibody (Ab00174-24.1; 1:200; Absolute Antibody). As a negative control, the BG4 primary antibody was omitted, with all other steps performed identically. Cells were subsequently incubated with an anti-mouse IgG secondary antibody (A11031; 1:1,000; Thermo Fisher Scientific) for 1 h at room temperature. Nuclei were stained with Hoechst (62249; 1:1000; Thermo Fisher Scientific) and mounted with SuperKine™ Enhanced Antifade Mounting Medium (BMU107; abbkine). Fluorescence imaging was performed on a super-resolution laser confocal microscope (Nikon AX NSPARC).

### The tissue was dissociated into single-cell suspensions

For tissue dissociation, Enzyme Mixture I was prepared using RPMI 1640 medium supplemented with collagenase IV (BS165–100 mg, 2 mg/mL) and DNase I (Roche, 11284932001, 0.5 mg/mL), which was used to digest the brain, craniofacial, limb, heart, liver, kidney, stomach, and intestinal tissues. Enzyme mixture II was formulated with RPMI 1640 medium, collagenase I (BS163–100 mg, 2 mg/mL), and DNase I, specifically for lung tissue digestion. The tissue was incubated with the enzyme digestion cocktail at 37 °C for 30 min. After digestion was completed, an equal volume of RPMI 1640 medium supplemented with 10% fetal bovine serum (FBS) was added to terminate the digestion. If red blood cells were abundant, red blood cell (RBC) lysis buffer (Beyotime, C3702-500ml) was added. Finally, cell counts and viability were determined using a Cellometer Mini cell counter.

### Library construction and next-generation sequencing

#### DNA G4 CUT&Tag

DNA G4 CUT&Tag was performed with an Illumina-compatible kit (Hunan Ruoyu Biotech) according to the manufacturer’s instructions. G4 CUT&Tag data were generated with two biological replicates across all 11 age groups. For each reaction, 4 × 10⁵ HEK293T cells or enzymatically dissociated single-cell suspensions from embryonic mouse tissues were captured with Concanavalin A (ConA)-coated magnetic beads and sequentially incubated with anti-DNA G-quadruplex structure antibody (BG4; MABE917, Sigma; 1:100) or IgG (CST, 68860), or a no-antibody (NA) control at 4 °C overnight, anti-FLAG M2 (F1804, Sigma; 1:50) for 1 h, goat anti-mouse IgG (GCT-02, Ruoyu; 1:100) for 1 h, and the pAG-Tn5 complex for 1 h (the latter three at room temperature). After tagmentation at 37 °C for 1 h, DNA was purified with AMPure XP beads and eluted in 22 µl TE. Libraries were amplified, purified again, quantified with a Qubit 4.0 fluorometer, and quality-checked on an Agilent 2100 Bioanalyzer (typical fragment size, 200–1,000 bp) before paired-end sequencing on a NovaSeq 6000 platform. For spike-in normalization (performed for E13.5 tissue samples), Drosophila melanogaster nuclei (Active Motif, 53173) were added immediately after cell counting (1 µl per 4 × 10⁵ cells), and anti-histone H2Av antibody (mAb; Active Motif, 61751; 1:100) was co-incubated with the BG4 primary antibody (1:100).

#### RNA-seq

RNA-seq data were generated with three biological replicates across three age groups (adult, middle-aged and old mice). For RNA-seq, one hundred thousand cells were used for each sample. A VAHTS mRNA Capture Beads 2.0 Kit was used to enrich mRNA, and an RNA-seq library was constructed using a True Prep DNA Library Prep Kit V2 for Illumina® (Vazyme, TD502). Finally, the library was sequenced using an Illumina Nova 6000 sequencer (Illumina). The data were analyzed following standard RNA-seq procedures.

#### ATAC-seq

ATAC-seq data were generated with two biological replicates across all 11 stages. For ATAC-seq, one hundred thousand cells were used for each sample. The cell nuclei were extracted using a cell nuclear isolation kit (52009–10; SHBIO, Shanghai). The Hyperactive ATAC-seq Library Prep Kit for Illumina (Vazyme, TD711) was used for DNA fragmentation, termination, extraction and library amplification. The concentration was measured with a Qubit 4.0 fluorometer, and sequencing was performed. DNA libraries will be sequenced on the NovaSeq 6000 platform. The data were analyzed following standard ATAC-seq procedures.

### Cell proliferation assay

HEK293T cells were seeded into 96-well plates at 5,000 cells per well. After 24 h, cells were treated with Topobexin at 5 µM for 6 h or at 4 or 8 µM for 24 or 48 h. Following treatment, CCK-8 reagent (Dojindo, Japan) was added to each well to a final concentration of 10%, and the optical density (OD) at 450 nm was measured using a microplate reader (SpectraMax iD3, Molecular Devices) until the OD of the control wells reached 0.8–1.2. Cell viability was calculated as (OD of treated wells − OD of blank wells)/ (OD of control wells − OD of blank wells) × 100%. All experiments were independently repeated at least three times, and data were analyzed using GraphPad Prism 8.

### Data sources and sample information

This study integrated newly generated sequencing data with publicly available datasets. The newly generated data comprised 182 DNA G4 CUT&Tag datasets spanning 11 tissues and 11 age groups, with two biological replicates per assayed tissue–age combination; 64 ATAC-seq datasets from E10.5, adult, middle-aged and old mice, with two biological replicates per assayed tissue–age combination; and 80 RNA-seq datasets from adult, middle-aged and old mice. The RNA-seq data comprised three biological replicates per assayed tissue–age combination, except for the old stomach group, which comprised two replicates. Detailed information on the newly generated data is provided in Supplementary Information, Table 1.

Publicly available ChIP-seq datasets for four histone modifications, together with ATAC-seq and RNA-seq datasets, were identified through the Encyclopedia of DNA Elements (ENCODE) Project, and the corresponding raw FASTQ files were downloaded from the Sequence Read Archive (SRA). These comprised H3K4me3 (*n* = 126), H3K27ac (*n* = 136), H3K9me3 (*n* = 134) and H3K27me3 (*n* = 134) ChIP-seq datasets, 118 ATAC-seq datasets spanning E11.5–E16.5 and P0, and 128 RNA-seq datasets spanning E10.5–E16.5 and P0. All publicly available datasets included two biological replicates per assayed tissue–stage combination; sample information and SRA run accessions (SRR) are provided in Supplementary Table 2.

In total, we analyzed 1,102 epigenomic and transcriptomic datasets from 11 major tissues representing all three germ layers in C57BL/6 mice. All data were processed from raw FASTQ files using consistent, assay-specific workflows, as described in the Methods.

### Data Processing and Alignment

#### CUT&Tag data processing

The raw sequencing data were first processed using fastp (v0.24.0) to remove adapters and low-quality bases. The filtering criteria included a sliding window quality check (4 bp window, mean quality **≥**15), trimming of terminal poly-G sequences, and retention of reads **≥**30 bp. Clean paired-end reads were aligned to the mouse (mm10) or human (hg38; for HEK293T cell-line data) reference genomes using Bowtie2 (v2.5.4) with parameters optimized for CUT&Tag data. Only high-quality alignments (MapQ score >30) were retained. Peak calling was performed using MACS2 (v2.2.7.1). For each assayed tissue–stage combination, reproducible G4 peaks were identified by intersecting peak intervals from the two biological replicates using BEDTools intersect (v2.31.1; -f 0.5 -F 0.5 -e). Overlapping intervals were retained if the overlap covered at least 50% of the length of either peak.

All G4 CUT&Tag datasets were processed using an identical computational pipeline and evaluated using predefined quality-control metrics, including post-filter sequencing quality, read retention, overall alignment rate, unique-pair alignment rate, effective alignment depth, duplicate removal, and FRiP-based peak enrichment. Sample-level results are provided in Supplementary Table 5.

For the spike-in validation datasets, reads were first aligned to the host genome, and read pairs unmapped to the host genome were subsequently aligned to the Drosophila melanogaster reference genome (dm6). Duplicate removal and mapping-quality filtering were applied to both genomes before counting retained dm6 fragments. Scaling factors were calculated separately for the two biological replicates within each tissue as SFi=sqrt (D1 x D2)/Di, where Di denotes the retained dm6 fragment count for replicate i. Host-genome coverage tracks were generated from the corresponding filtered host-genome BAM files using deepTools bamCoverage with 25-bp bins and 75-bp smoothing, applying the corresponding SF. Tracks from the two biological replicates were averaged with equal weights using bigwig Average. Drosophila reads were used only for SF estimation and were excluded from host-genome tracks.

#### ATAC-seq data processing

The ATAC-seq raw reads were filtered using fastp (v0.24.0) with stringent parameters (–qualified_quality_phred 20 –length_required 25 –detect_adapter_for_pe) to trim adapters and poly-G/X tails. Clean reads were aligned to the reference genome using Bowtie2 (v2.5.4). Post-alignment processing included the removal of mitochondrial reads and PCR duplicates via Picard (v2.27.5). To account for the Tn5 transposase binding offset, peak calling was performed using MACS2 (v2.2.7.1) with a specific shift strategy: –nomodel –shift –75 –extsize 150 – keep-dup all. For each assayed tissue–stage combination, reproducible ATAC-seq peaks were identified by intersecting peak intervals from the two biological replicates using BEDTools intersect, requiring an overlap covering at least 50% of the length of either peak.

#### ChIP-seq data processing

Quality control and adapter trimming were performed using Trimmomatic. Clean reads were aligned to the reference genome using Bowtie2 (v2.5.4) in end-to-end mode (–very sensitive). After removing PCR duplicates with Picard and filtering for MapQ > 30, peaks were called independently from the deduplicated BAM file of each immunoprecipitated sample using MACS2 (v2.2.7.1) in treatment-only mode. For narrow histone marks, including H3K4me3 and H3K27ac, peaks were called using the following parameters: macs2 callpeak -t <BAM> -f BAMPE -g mm --keep-dup all -q 0.05. Thus, an explicitly specified q-value threshold of 0.05 was applied for narrow-peak calling. For the broad marks H3K27me3 and H3K9me3, MACS2 was run with -f BAM -g mm --nomodel --extsize 268 or 226, respectively, together with --broad --broad-cutoff 0.1 --keep-dup all. The values were derived from the median fragment lengths predicted in the initial runs that successfully built a model: 268 bp across 133 H3K27me3 samples and 225.5 bp across 26 H3K9me3 samples, with the latter rounded to 226 bp. For each histone modification (H3K4me3, H3K27ac, H3K9me3, and H3K27me3) and assayed tissue–stage combination, reproducible peaks were identified by intersecting peak intervals from the two biological replicates using BEDTools intersect, requiring an overlap covering at least 50% of the length of either peak.

#### RNA-seq data processing

The RNA-seq raw reads were quality controlled and trimmed using fastp (v0.24.0). Use the HISAT2 (v2.2.1) alignment tool to align the quality-controlled data and generate clean reads. Gene-level quantification was performed using featureCounts, generating a raw count matrix for subsequent differential expression analysis.

### Characterization of the DNA G4 landscape

#### Correlation Among G4 Samples

To evaluate the consistency of biological replicates in G4 CUT&Tag and the similarity of signals across different tissues and developmental stages, we included 91 tissue–developmental stage conditions, each comprising two independent biological replicates, for a total of 182 CPM-normalized BigWig signal tracks. Comparisons were categorized based on the tissue and developmental stage of the samples into four groups: same tissue, same stage; same tissue, different stages; different tissues, same stage; and different tissues, different stages. This analysis included only Rep1–Rep2 comparisons. Box-and-whisker plots of the correlation coefficient distributions for the four categories were generated, with scatter plots of all comparisons overlaid. The box represents the lower and upper quartiles; the horizontal line within the box indicates the median; and the whiskers extend to the outermost observations within 1.5 times the interquartile range from the box boundaries.

#### Clustering analysis

*K*-means clustering analysis was performed as follows. First, signal values across different samples were standardized using row-wise *Z*-score normalization, and signals with zero variance were removed. *K*-means clustering was then applied to the standardized matrix to group G4 loci according to their signal patterns across tissues and developmental stages. The number of clusters was set to *k* = 8, with 25 random initializations and a maximum of 100 iterations. Finally, G4 loci were ordered according to their *K*-means cluster assignments, whereas sample columns were arranged according to the predefined tissue and developmental-stage order without clustering the sample columns.

Hierarchical clustering analysis was performed at the sample level. First, signals were extracted from each BigWig file, and these regions across different samples were merged to generate consensus regions. Subsequently, the average signal value for each sample was calculated for these consensus regions, followed by logarithmic transformation and row-wise *Z*-score normalization. Based on the standardized regional signal spectra, sample similarity was calculated using the Pearson correlation coefficient. A distance matrix was then constructed, defined as 1−r (where r represents the Pearson correlation coefficient), and the Ward.D2 hierarchical clustering algorithm was used to group samples according to the similarity of their whole-genome signal spectra.

#### G4 Peak Annotation

DNA G4 peaks were annotated using the “annotatePeak” function in ChIPseeker (v1.42.1)^82^, with TxDb.Mmusculus.UCSC.mm10.knownGene (v3.10.0) providing mouse mm10 transcript annotations and org.Mm.eg.db (v3.20.0) providing gene identifiers. Each peak was assigned to the nearest annotated transcription start site (TSS) and its corresponding gene, irrespective of upstream or downstream location. Promoters were defined as regions within ±3 kb of a TSS. Peaks overlapping multiple genomic features were classified according to ChIPseeker**’**s default annotation priority: promoter, 5**′** UTR, 3**′** UTR, exon, intron, downstream, and intergenic regions. Peaks annotated as Promoter (**≤**1 kb), Promoter (1**–**2 kb), or Promoter (2**–**3 kb) were classified as promoter-associated G4; all remaining peaks were classified as non-promoter-associated G4. Each peak was assigned to a single gene, while multiple peaks could map to the same gene. Gene-level G4 signal was calculated as the arithmetic mean of the signals across all peaks assigned to that gene.

#### Differential G4 peaks analysis

To systematically assess developmental changes in G4 signals across tissues, raw CUT&Tag counts from all tissues and stages were combined into a unified peak count matrix, and low-signal peaks were filtered. Differential analysis was performed using edgeR for adjacent stages within each tissue, with the earlier stage serving as the reference. Low-count regions were filtered using filterByExpr, followed by trimmed mean of M-values (TMM) normalization, robust dispersion estimation, and generalized linear model quasi-likelihood F-tests. P values were adjusted using the Benjamini–Hochberg procedure within each comparison. Peaks with a false discovery rate (FDR) < 0.05 and |log₂ fold change (FC)| **≥** 1 were defined as differential G4 peaks; Positive and negative log₂FC values indicated G4 gain and G4 loss, respectively.

Differential peaks were annotated and classified as described above. Differential peaks were summarized separately for the Total, Promoter, and Non-promoter categories, and their log₂FC distributions were visualized by tissue and stage comparison, with predefined tissue-related genes of interest labeled.

#### Assessment of G4 CUT&Tag Signal Enrichment Relative to Negative Controls

To evaluate the enrichment profile of G4 CUT&Tag signals relative to negative controls, matched IgG controls and antibody-free (NA) controls were included for each of the six E12.5 tissue groups. When comparing signal intensity and sequence characteristics, IgG and NA were treated as independent negative controls. Signal profiles were extracted from the regions surrounding TSSs using deepTools (v3.5.1), with a coverage range of ±3 kb and a bin size of 50 bp. The TSS set was filtered to exclude duplicate sites and sites lacking a complete analysis window. The same TSS set, genomic window, bin size, and mapping scale were used for analysis across all three groups within each tissue.

Bidirectional known-motif enrichment analysis was performed using HOMER (v4.11). For each tissue group, peaks from the merged G4 and IgG peak sets were ranked according to the narrowPeak −log10(q-value), with signal value and score used as secondary ranking criteria. The same number of peaks was selected for the three groups, with a maximum of 1,000 peaks per group. For each selected peak, a 200-bp sequence centered on the summit was extracted; When a valid summit was unavailable, the midpoint of the peak interval was used. Four target/background comparisons were performed: G4 target versus IgG background and IgG target versus G4 background. The mm10 reference genome and the HOMER vertebrate known-motif set were used, with the corresponding background sequences specified for each comparison.

Canonical PQS was defined according to the established G4 sequence rule as four G-tracts containing at least three guanines, separated by three loops of 1–7 nucleotides: G3+N1–7G3+N1–7G3+N1–7G3+^83^.This sequence rule has also been used in systematic genome-wide searches for putative quadruplex-forming motifs^84^. For the G4, IgG, and NA data, full peak sequences were extracted from the mm10 reference genome and scanned in both the forward and reverse-complement orientations using the pattern G{3,}[ACGT]{1,7}G{3,}[ACGT]{1,7}G{3,}[ACGT]{1,7}G{3,}. A peak was classified as PQS-positive if at least one matching motif was detected, and each peak was counted only once. The PQS-positive percentage was calculated as the number of PQS-positive peaks divided by the total number of analyzed peaks, multiplied by 100.

### Multiomics integrative analysis

#### Global signal profiling

The computeMatrix and plotProfile modules of deepTools (v3.5.1) were used to plot the signal distributions of DNA G4 and histone modifications around TSS, with TSS coordinates obtained from the mm10 refFlat annotation. The display range for DNA G4, H3K4me3, and H3K27ac is 3 kb upstream and downstream of the TSS, while that for H3K9me3 and H3K27me3 is 5 kb upstream and downstream.

#### Epigenetic association of G4 with histone modifications

To compare the genome-wide signal distributions of DNA G4 and histone modifications across tissues and developmental stages, we used preprocessed and normalized BigWig files with biological replicates combined for each tissue–developmental stage condition. Using multiBigwigSummary, we extracted mean signals for G4, H3K4me3, H3K27ac, H3K27me3, and H3K9me3 from a common set of non-overlapping 10-kb windows covering the canonical chromosomes of the mouse reference genome mm10 (chr1–19, chrX, and chrY). Windows shorter than 10 kb at chromosome ends were retained. If any track contained a nonfinite mean signal (NA/NaN, or positive or negative infinity) in a window, that window was excluded from all tracks. All finite zero values were retained, including windows with zero signal across all tracks. No zero imputation or log transformation was applied. Pairwise Pearson correlation coefficients were calculated between samples using signals across these shared windows. The correlation matrix was displayed in a fixed order by assay, tissue, and developmental stage without hierarchical clustering, with corresponding annotation bars along the top and right sides of the heatmap. For boxplots, correlations between G4 and each histone modification were selected only from samples matched by tissue and developmental stage, and their distributions were summarized across conditions.

Chromatin states were segmented using ChromHMM (v1.26)^85^ to characterize the combinatorial patterns of G4 signals and histone modifications. The analysis covered 12 tissue-developmental stage combinations across 11 tissues: heart, forebrain, midbrain, hindbrain, craniofacial tissues, and limbs at E13.5; liver, kidney, and lung at E15.5; and the stomach and intestine at P0. For each tissue-developmental stage combination, a 15-state hidden Markov model was trained using LearnModel. The resulting genomic segmentation results and emission probability matrices were used to characterize the state-specific combinations of G4 and histone modification signals. The G4 emission probability represents the estimated probability of the presence of the binarized G4 signal under the conditions of a given chromatin state.

To identify patterns of variation in G4 and the four histones, we used bigwigCompare to generate signal matrices for each, and then identified shared genes by taking the intersection of genes across these matrices. If fewer than 50 shared genes were obtained, the developmental stage coverage requirement was relaxed to at least 80% of the valid shared developmental stages, with the required number of developmental stages rounded up. Candidate genes were then sorted in descending order, and the top 50 genes were selected for visualization.

#### G4 and chromatin accessibility integrative analysis

To compare the genome-wide signal distributions of DNA G4 and chromatin accessibility across tissues and developmental stages, we used preprocessed and normalized BigWig files in which biological replicates had been combined for each tissue–developmental stage condition. Mean G4 and ATAC-seq signals were extracted using multiBigwigSummary from deepTools. Genomic windows were derived from non-overlapping 10-kb windows covering the canonical chromosomes of the mouse reference genome mm10, with shorter terminal windows retained. Before calculating correlations, all G4 and ATAC-seq window means were confirmed to be finite. All finite zero values were retained, including windows with zero signal across all tracks. No zero imputation, log transformation, or outlier removal was performed. Pairwise Pearson correlation coefficients were calculated among 91 G4 and 91 ATAC-seq tracks using these shared windows. The independently calculated G4 internal correlation matrix was checked against the corresponding matrix from the G4–histone analysis. The complete correlation matrix was visualized as a heatmap in a fixed order by assay, tissue, and developmental stage, without hierarchical clustering, with corresponding annotation bars along the top and right sides. The boxplot included only G4–ATAC-seq sample pairs matched by tissue and developmental stage, yielding 91 matched conditions, each represented by one Pearson correlation coefficient. Whiskers extend to the most extreme observations within 1.5 times the box height from the corresponding box boundary.

For peak-overlap analysis, each matched biological replicate was analyzed independently. A G4 peak was considered to overlap an ATAC-seq peak if the overlapping region covered at least 50% of each peak’s length. The overlap fraction was calculated as the number of G4 peaks overlapping at least one ATAC-seq peak divided by the total number of G4 peaks.

Differential analysis of G4 CUT&Tag data was first performed between each pair of consecutive developmental stages to identify G4 regions with increased or decreased signal. Within each tissue, G4 Gain and G4 Loss regions identified across all stage comparisons were pooled and merged using the reduce function in GenomicRanges to generate a non-redundant set of G4 differential regions. This merging step was used solely to construct a unified set of G4 regions. ATAC-seq data were then analyzed using DESeq2, with developmental stage as the main factor and the later stage contrasted against the immediately preceding stage. Regions with a log2 fold change greater than 1 were classified as Gain, whereas those with a log2 fold change less than −1 were classified as Loss. For each consecutive-stage comparison, the tissue-specific merged G4 differential regions were compared with the corresponding ATAC Gain and ATAC Loss regions using genomic interval overlap analysis. A G4 region overlapping an ATAC Gain region was classified as ATAC Gain. A region overlapping an ATAC Loss region but not an ATAC Gain region was classified as ATAC Loss, while a region overlapping neither category was classified as ATAC Unchanged. Thus, regions overlapping both ATAC Gain and ATAC Loss were assigned to ATAC Gain. This analysis was used to assess the spatial association between merged G4 differential regions and changes in chromatin accessibility.

Peaks were annotated using the ChIPseeker workflow described above. Gene Ontology (GO) and Kyoto Encyclopedia of Genes and Genomes (KEGG) pathway enrichment analyses were then performed on the associated genes in each category using clusterProfiler.

For each matched stage-tissue combination, the average signal values for genes within the promoter region were extracted separately from the G4 CUT&Tag and ATAC-seq signal matrices. These two datasets were matched based on gene names. To reduce the impact of outliers, the G4 and ATAC signals were filtered using the 0.5th and 99.5th percentiles, respectively; Only genes that met the criteria in both ranges were retained. Subsequently, the filtered G4 and ATAC signals were each transformed using a rank-based inverse normal transformation, converting ranks to quantiles of a standard normal distribution. Based on the data obtained through this process, the Pearson correlation coefficients and their P-values were calculated.

To assess the genome-wide correlation between chromatin accessibility and DNA G4 signals, the multiBigwigSummary bins mode of deepTools was used to jointly summarize the BigWig signal tracks from ATAC-seq and G4 CUT&Tag with a window size of 10 kb. The methods for handling missing values, filtering signal-free windows, and calculating Pearson correlation coefficients were the same as those used in the aforementioned analysis of the correlation between G4 and histone modifications. A correlation heatmap was generated using ComplexHeatmap, with both axes using the same sample order and labeled with assay type, tissue, and developmental stage.

#### Transcriptional regulatory potential and spatiotemporal dynamics

To characterize the transcriptional and functional features of genes associated with differential DNA G4 peaks, analyses were performed separately for the Total, Promoter, and Non-promoter categories defined above. Associated genes were matched to RNA-seq expression data from the corresponding tissues and stages. Split violin plots were generated for each tissue and adjacent-stage comparison, with the left and right halves showing expression distributions in the earlier and later stages, respectively. For functional characterization, unique Entrez gene identifiers associated with differential DNA G4 peaks in each tissue were subjected to GO and KEGG over-representation analyses using clusterProfiler, with annotated mouse genes as the background. Enrichment significance was assessed using a BH-adjusted *P*-value threshold of 0.05 and a q-value cutoff of 0.05. Enriched terms were visualized as bubble plots, with bubble size indicating the number of associated genes and color representing −log_10_ (P value).

#### Mfuzz clustering analysis of temporal patterns

Fuzzy c-means clustering was performed using the Mfuzz package to identify temporal patterns in gene-level signals^86^. Analyses were conducted separately for each tissue, with DNA G4 signals in promoter and gene-body regions clustered independently. The temporal profile of each gene was first standardized across time points using z-scores with the standardize function. Candidate cluster numbers from 2 to 10 were evaluated with the fuzzification parameter m fixed at 1.25, and the cluster number yielding the highest valid mean silhouette coefficient was selected^87^. The parameter m was subsequently evaluated from 1.25 to 3.0 in increments of 0.25. Among candidate solutions with a minimum inter-centroid distance greater than 0.5, the m value yielding the smallest minimum inter-centroid distance was selected for the final clustering. Each gene was assigned to the cluster with the highest membership score, and assignments with a maximum membership score **≥**0.5 were designated as high confidence. Following Mfuzz clustering, GO over-representation analysis was performed using the enrichGO function in the clusterProfiler package. GO terms were ranked in ascending order of nominal P value, and up to five top-ranked terms were displayed for each cluster. GO term labels were colored to match the corresponding DNA G4 temporal profile, indicating their cluster affiliation.

### Interactive web server Implementation

#### Web architecture development

The MG4A was developed as a web-based database system using Python and Django. The project uses Python 3.10 or later and manages software dependencies through a requirements.txt file and an isolated virtual environment. Django management commands are used for database migrations, static file collection, administrator account creation, database shell access, and automated testing. The backend follows a modular project structure and provides core functionality for data management and retrieval.

#### Identification and Visualization of Shared Promoter-Associated Genes

For each tissue and developmental or aging stage, peaks shared between the two biological replicates of each assay (DNA G4 CUT&Tag, ATAC-seq, H3K4me3, and H3K27ac) were identified using BEDTools intersect (v2.31.1; -f 0.5 -F 0.5 -e), requiring an overlap covering at least 50% of either peak’s length. Retained peaks were annotated using the ChIPseeker workflow described above. For each assay, unique gene symbols associated with promoter-annotated peaks were extracted after excluding missing values.

Within each tissue and stage, shared promoter-associated genes were identified by intersecting gene sets across all available assays. Embryonic, P0, and adult stages required DNA G4 data and at least one additional assay, whereas middle-aged and old stages required both DNA G4 and ATAC-seq data. Shared promoter-associated genes were matched to RNA-seq expression data from the corresponding tissues and stages.

The website provided links to the corresponding gene entries in the Mouse Genome Informatics (MGI; https://www.informatics.jax.org/) database. Expression trajectories were displayed as line plots of TPM values across the available stages.

#### Analysis and visualization of DNA G4 peaks

To facilitate a multifaceted exploration of the evolution of DNA G4, independent tissue-specific consensus peak count matrices and analyzed differential peaks between adjacent developmental stages within each tissue. Statistical tests, significance thresholds, and peak annotation all followed the aforementioned workflow, using earlier developmental stages as a reference. Volcano plots were generated separately for “total peaks,” “promoter peaks,” and “non-promoter peaks.” GO and KEGG enrichment analyses were performed on genes associated with differentially expressed peaks using clusterProfiler.

## Statistical analysis

Statistical analyses were conducted using R software (v4.4.3) and GraphPad Prism 9 (GraphPad Software, USA). Data normality was assessed using the Shapiro-Wilk test, and the results are expressed as the mean ± standard error of the mean (SEM). For normally distributed data, an unpaired Student’s t test was used for comparisons between two groups, and one-way ANOVA was applied for multiple-group comparisons. For non-normally distributed data, the Mann-Whitney test was used for two-group comparisons, and the Kruskal-Wallis test was used for multiple-group comparisons. Statistical significance was defined as follows: ns = not statistically significant; * *P* < 0.05; ** *P* < 0.01; *** *P* < 0.001; and **** *P* < 0.0001.

## Data Availability

All the raw sequencing data generated during this work have been submitted to the National Genomics Data Center, Beijing Institute of Genomics, Chinese Academy of Sciences/China National Center for Bioinformation (https://www.cncb.ac.cn/) under the accession number CRA038124 and HRA016461 (BioProject PRJCA056678). Users can also interactively browse and download processed omics datasets via our online Mouse G-quadruplex Atlas portal (https://db.genomics.cn/mg4a/).

## Funding and Acknowledgement

This work was supported by the National Key R&D program (Grant No.2024YFC3405404), National Natural Science Foundation of China (32170819 to Jiawei Xu), Joint fund for the cultivation of superior disciplines (222301420013 to Jiawei Xu), Natural Science Foundation of Henan Province (252300421001 to Jiawei Xu), Leading medical and health personnel of Central Plains region (to Jiawei Xu), Henan Province medical science and technology research project of the major project of the province (SBGJ202401007 to Jiawei Xu), Henan Province University science and technology innovation team (24IRTSTHN037 to Jiawei Xu), Scientific Research Innovation team of the First Affiliated Hospital of Zhengzhou University Excellent innovation team (ZYCXTD2023004 to Jiawei Xu), Henan Province medical appropriate technology extension project (to Jiawei Xu), and Henan Zhongyuan Medical Science and Technology Innovation Development Foundation (ZYYC202304ZD to Jiawei Xu). Supported by National Supercomputing Center in Zhengzhou.

## Author contributions

Study conceived and overseen by JWX, SHL, and ZMC. Tissue collections performed by XD, YXH, YLT, FY, LLC, and YGY. Experiments performed by XD, YXH, YLT, and FY. Data curation and processing by XD, YXH, and XX. Analysis performed by XD, MYX, XX, HHW, MML, and HTY. XD wrote the manuscript with support and contributions from all authors.

## Competing interests

The authors declare no competing interests.

## Notes

### Competing Interest Statement

The authors have declared no competing interest.

