## Supplementary Figures and Tables for "Atlas and reprogramming of DNA G-quadruplex structures during the mouse lifespan": Supplementary Figures.pdf

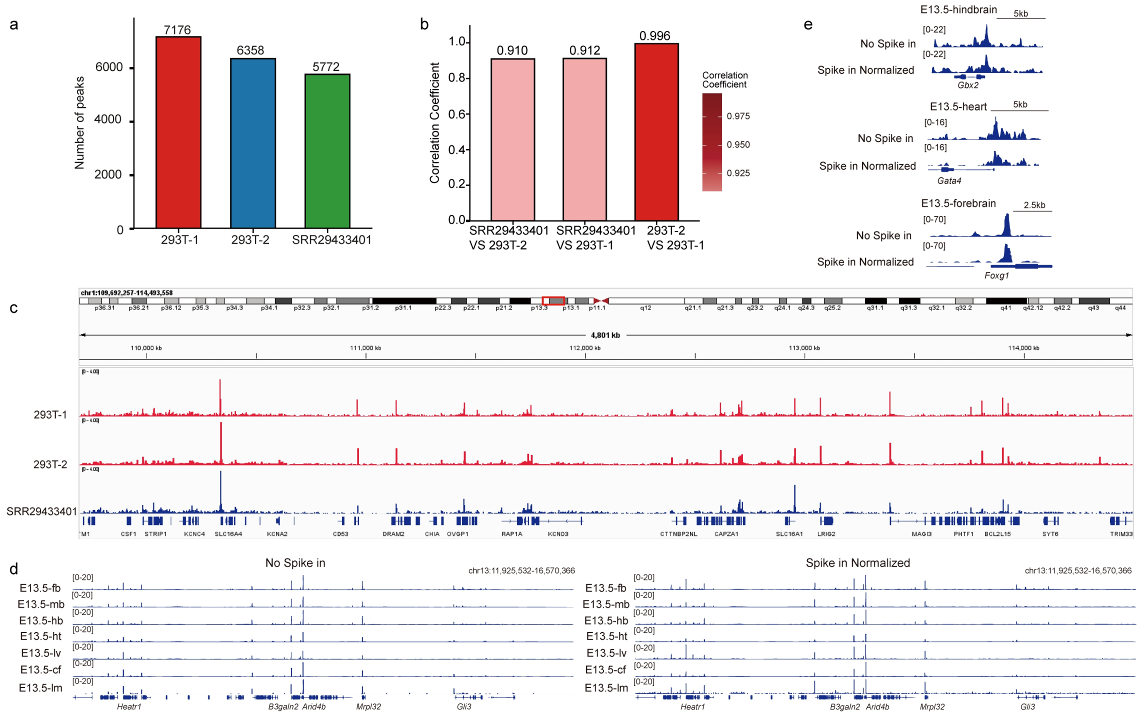


**Extended Data Fig. 1 Robust and specific genome-wide mapping of DNA G4 by CUT&Tag.**

**a**, Number of DNA G4 peaks between DNA G4 CUT&Tag data of the human embryonic kidney 293T cell line and the SRR29433401.

**b**, Spearman’s correlations between DNA G4 CUT&Tag data of the human embryonic kidney 293T cell line and SRR29433401.

**c**, Genomic view of DNA G4 CUT&Tag data of the human embryonic kidney 293T cell line and the SRR29433401.

**d**, Representative G4 CUT&Tag signals at tissue-relevant gene loci before and after Drosophila spike-in normalization at E13.5.

**e**, Genome browser views of G4 CUT&Tag signals before and after Drosophila spike-in normalization at E13.5.

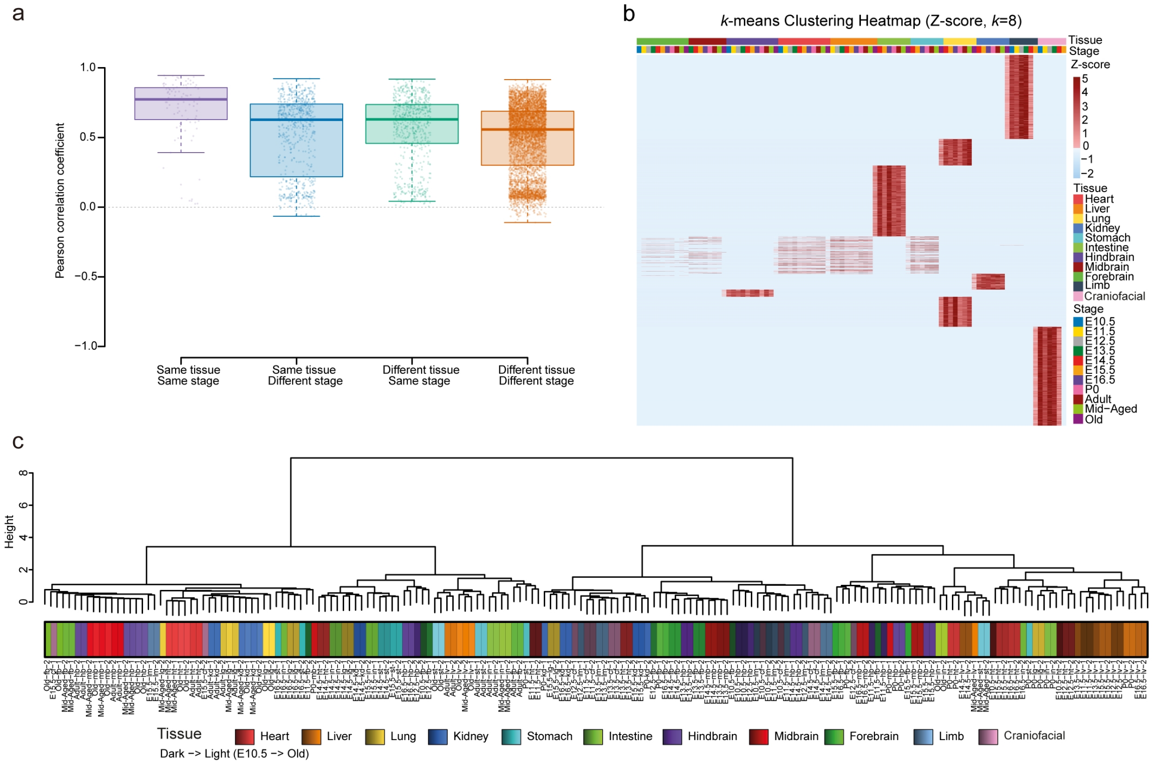


**Extended Data Fig. 2 Global characterization and clustering of tissue-stage-specific DNA G4 profiles.**

**a**, Cross-repeat correlations of G4 CUT&Tag signals across different tissues and developmental stages; each data point represents the Pearson correlation coefficient between the signals from samples of Repeat 1 and Repeat 2 across 10-kb windows throughout the genome.

**b**, *k*-means clustering of DNA G4 peaks across tissue-stages ($k = 8$).

**c**, Hierarchical clustering of DNA G4 data of multi-tissues during multi-stage.

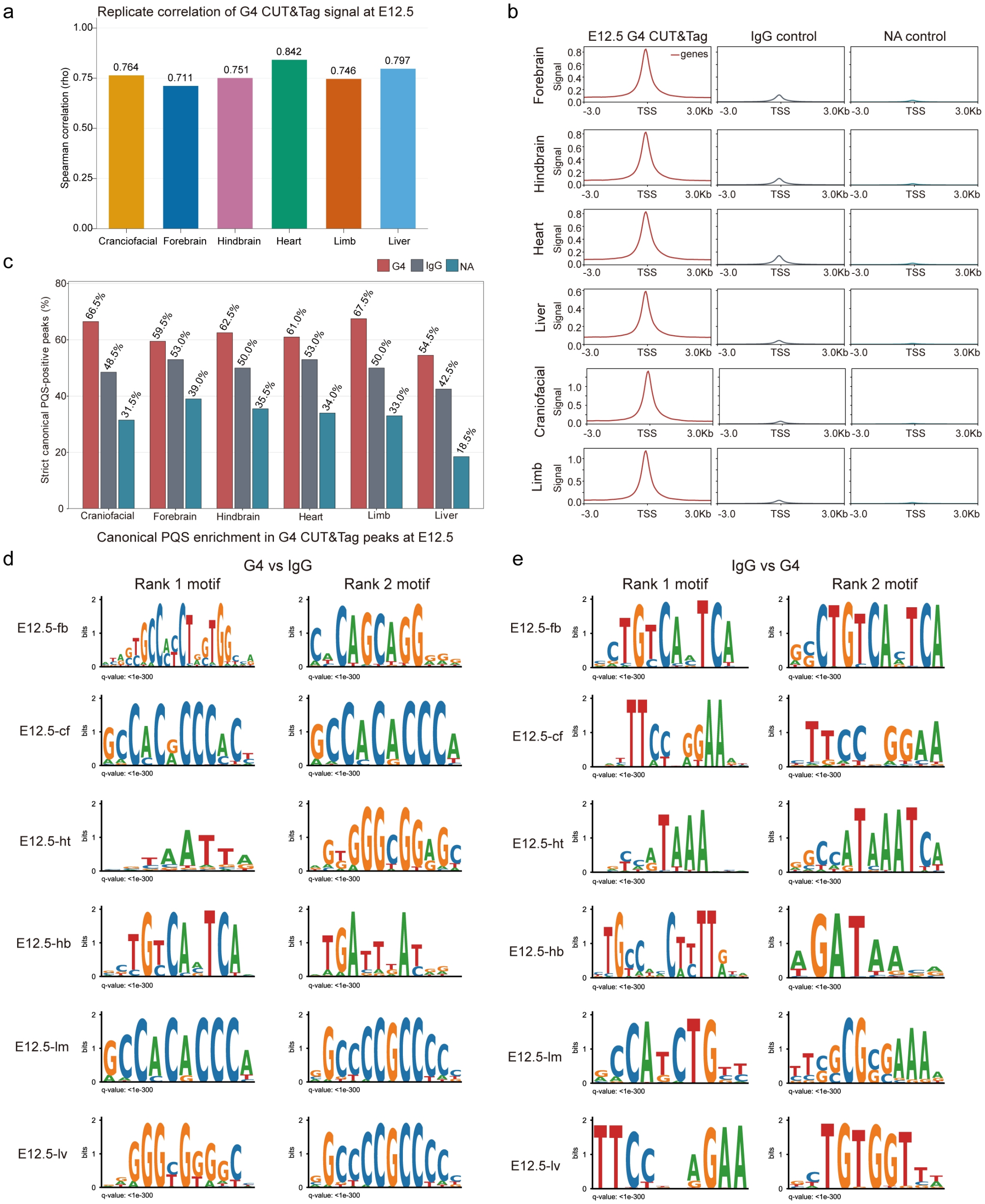


**Extended Data Fig. 3 Quality assessment of G4 CUT&Tag in embryonic tissues of mice**

**a**, Bar plots of Spearman correlation coefficients ($\rho$) for normalized G4 CUT&Tag signals between biological replicates in the six E12.5 mouse tissues.

**b**, Metagene analysis of G4 CUT&Tag and control signals at E12.5. Average profiles of G4 CUT&Tag, IgG control, and no-primary-antibody (NA) control across all protein-coding genes (±3 kb from TSS) in six E12.5 mouse tissues.

**c**, Bar plots showing the percentage of peaks harboring at least one strict canonical potential G-quadruplex sequence (PQS; Strict canonical PQSs were defined using the pattern G{3,}N{1–7}G{3,}N{1–7}G{3,}N{1–7}G{3,}, scanned on both strands) among G4, IgG and no-antibody (NA) CUT&Tag peaks in E12.5.

**d**, Top two enriched known sequence motifs in G4-enriched regions relative to IgG control regions across six E12.5 mouse embryonic tissues.

**e**, Top two enriched known sequence motifs in IgG control regions relative to G4-enriched regions across the same tissues. For **d** and **e**, motif enrichment was assessed using HOMER, with the corresponding G4 or IgG regions serving as the target and the other set as the background. The total height of each nucleotide stack represents information content (bits), and individual letter heights are proportional to nucleotide frequencies within each stack.

a

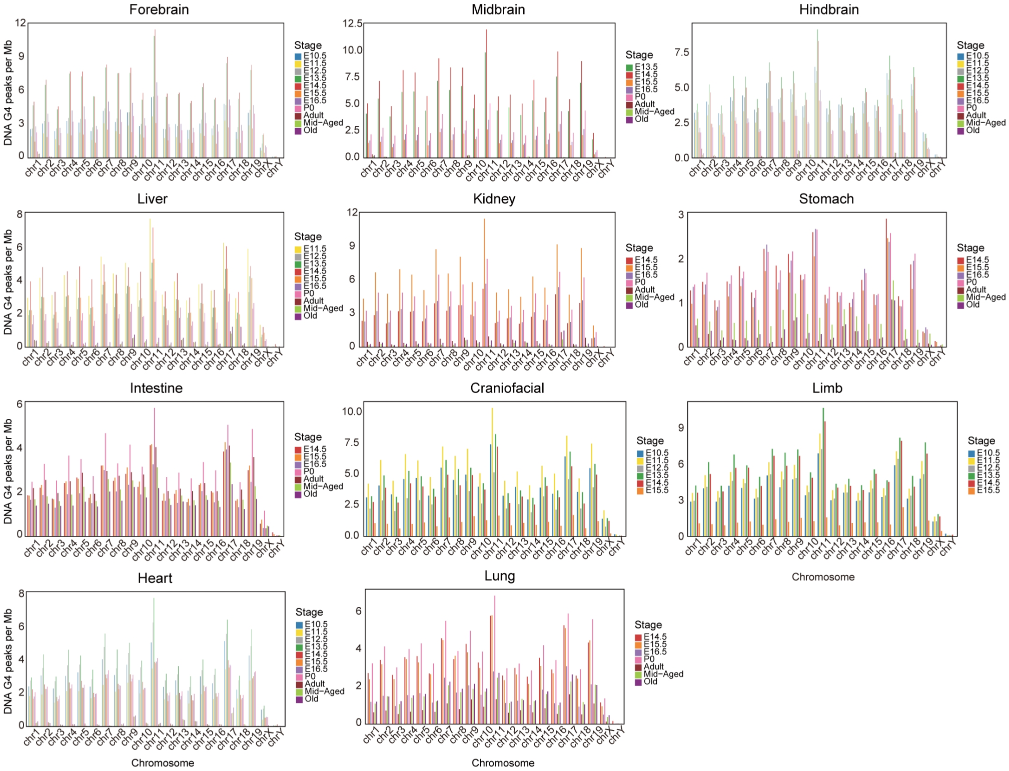


b

BG4 immunohistochemistry and quantification in mouse tissues

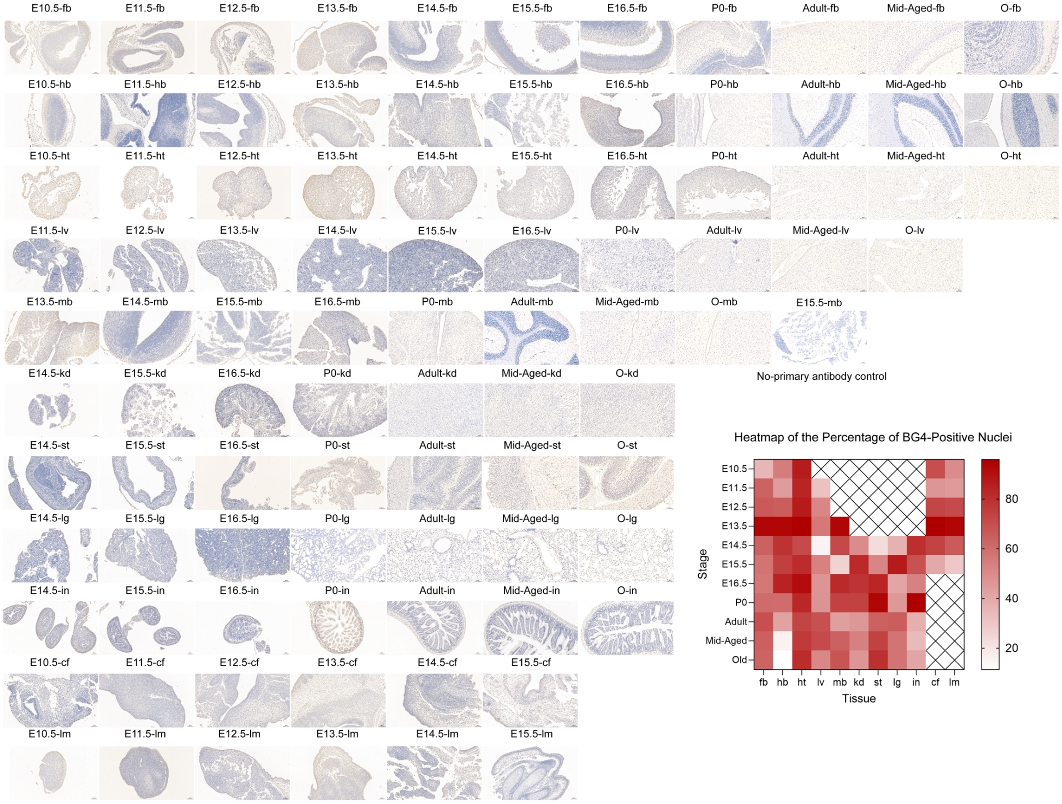

**Extended Data Fig. 4 Transient bursts of DNA G4 structures during early development decline to a steady state in postnatal life.**

**a**, Bar plots of DNA G4 peaks on each chromosome in multiple tissues of mice during the development.

**b,** BG4 immunohistochemical analysis across mouse development and aging. Representative BG4 immunohistochemistry images of the indicated tissues (fb, forebrain; mb, midbrain; hb, hindbrain; cf, craniofacial; ht, heart; lv, liver; kd, kidney; st, stomach; lg, lung; in, intestine; lm, limb) at the indicated developmental and postnatal stages. A no-primary-antibody control in E15.5 midbrain was included to assess nonspecific background staining. The heatmap shows the mean percentage of BG4–positive nuclei for each tissue–stage combination. For each biological replicate and tissue–stage combination, at least six randomly selected fields of equal size were imaged at 20 × magnification and quantified using the Nucleic Positive Number module in AIpathwell (Servicebio, v2.1.1). Field-level values were averaged per replicate; heatmap values represent the means of three biological replicates ($n = 3$). Scale bar, 100 μm.

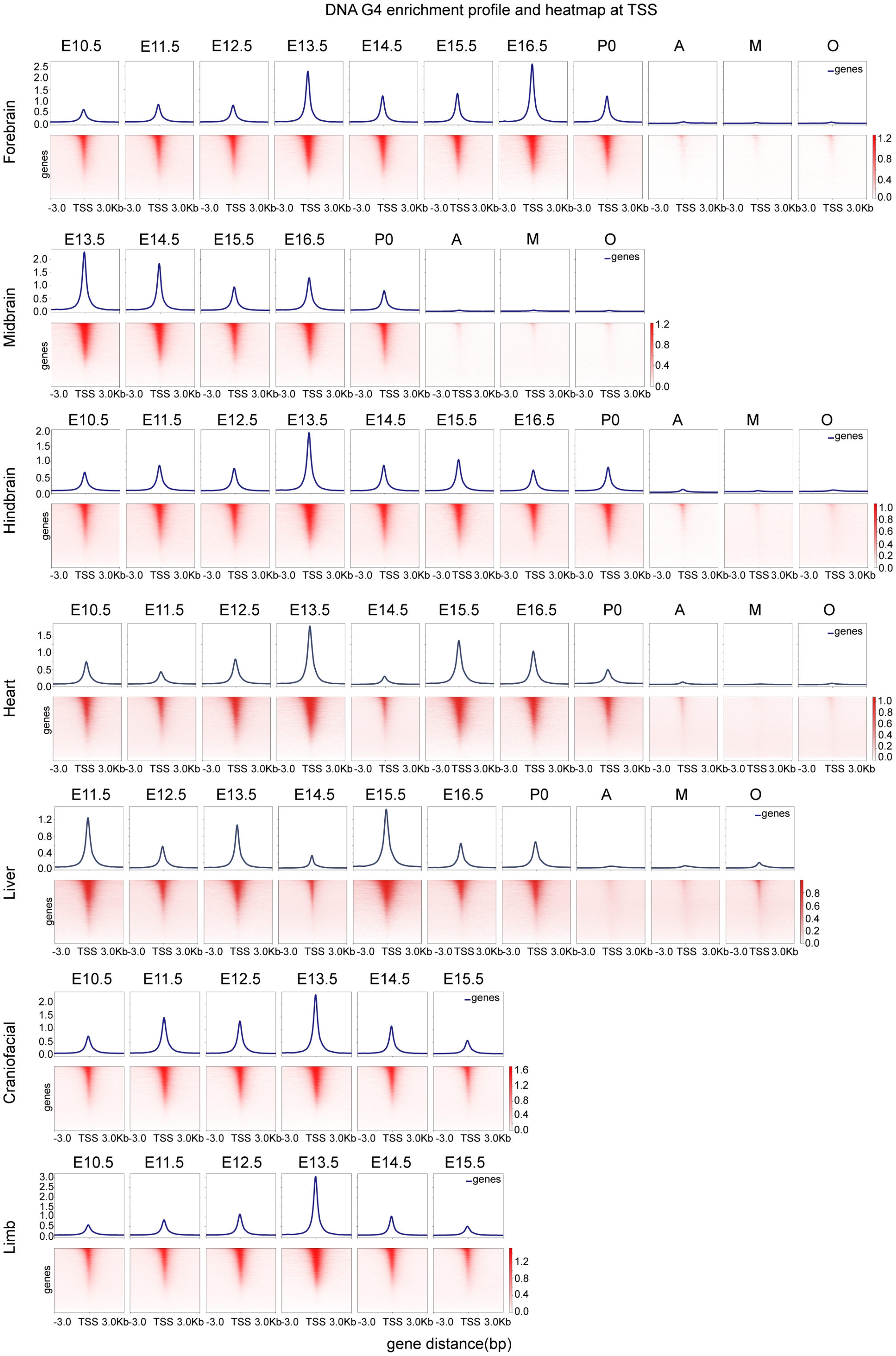



**Extended Data Fig. 5 The DNA G4 region TSS signal enrichment line chart during the development of multi-tissues in mice.**

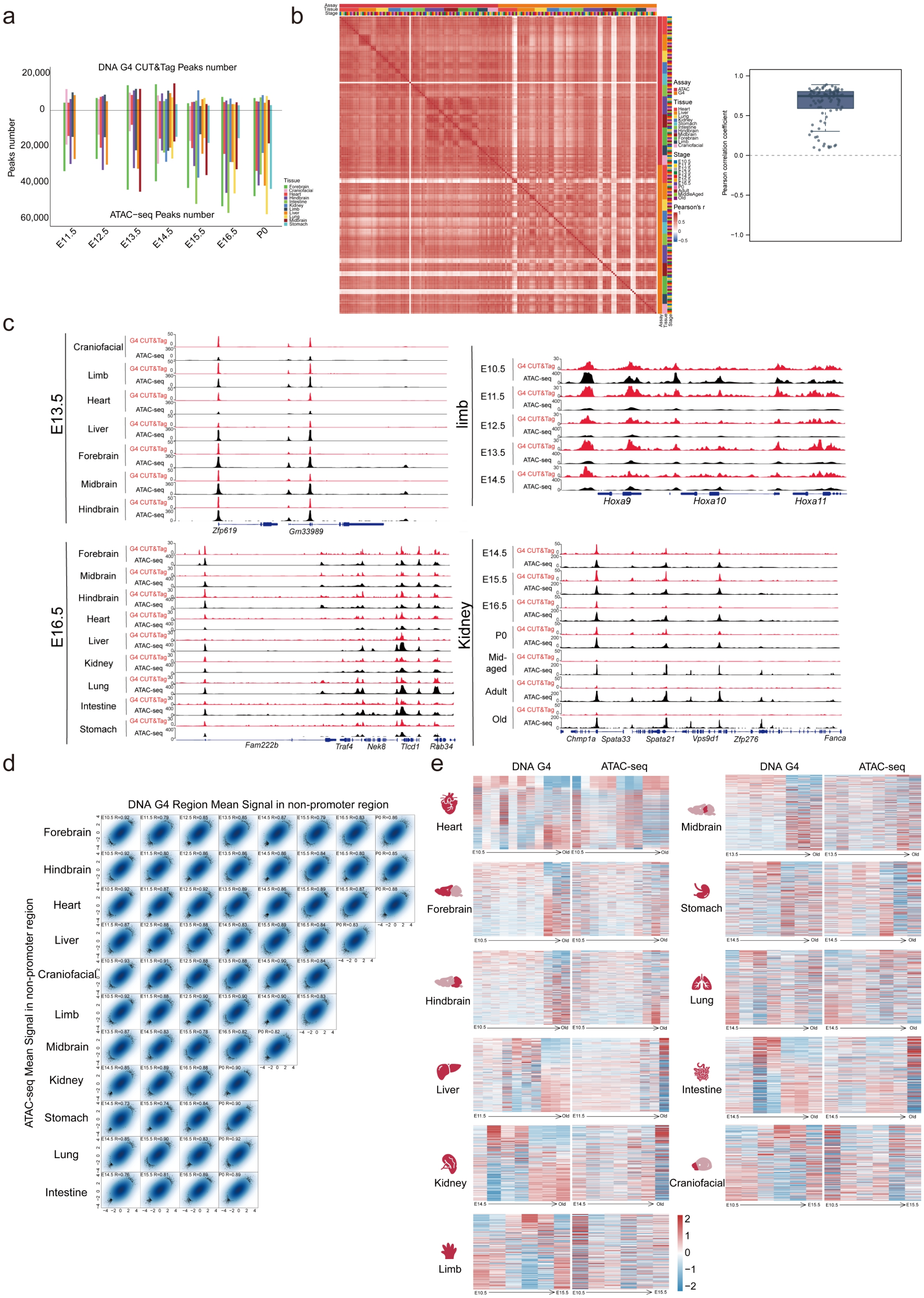

a
DNA G4 CUT&Tag Peaks number
ATAC−seq Peaks number
Peaks number
20,000
0
20,000
40,000
60,000
E11.5
E12.5
E13.5
E14.5
E15.5
E16.5
P0
Tissue
Forebrain
Craniofacial
Heart
Hindbrain
Intestine
Kidney
Limb
Liver
Lung
Midbrain
Stomach
b
Assay
Tissue
Stage
Assay
ATAC
G4
Tissue
Heart
Liver
Lung
Kidney
Stomach
Intestine
Hindbrain
Midbrain
Forebrain
Limb
Craniofacial
Stage
E10.5
E11.5
E12.5
E13.5
E14.5
E15.5
E16.5
P0
Adult
MiddleAged
Old
Pearson's r
1
0.5
0
−0.5
Assay
Tissue
Stage
Pearson correlation coefficient
1.0
0.5
0.0
−0.5
−1.0
c
E13.5
G4 CUT&Tag 50 0
ATAC-seq 360 0
Craniofacial
Limb
Heart
Liver
Forebrain
Midbrain
Hindbrain
Zfp619
Gm33989
limb
G4 CUT&Tag 30 0
ATAC-seq 400 0
E10.5
E11.5
E12.5
E13.5
E14.5
Hoxa9
Hoxa10
Hoxa11
E16.5
G4 CUT&Tag 30 0
ATAC-seq 400 0
Forebrain
Midbrain
Hindbrain
Heart
Liver
Kidney
Lung
Intestine
Stomach
Fam222b
Traf4
Nek8
Tlcd1
Rab34
Kidney
G4 CUT&Tag 50 0
ATAC-seq 200 0
E14.5
E15.5
E16.5
P0
Mid-aged
Adult
Old
Chmp1a
Spata33
Spata21
Vps9d1
Zfp276
Fanca
d
DNA G4 Region Mean Signal in non-promoter region
ATAC-seq Mean Signal in non-promoter region
Forebrain
E10.5 R=0.92
E11.5 R=0.79
E12.5 R=0.85
E13.5 R=0.85
E14.5 R=0.87
E15.5 R=0.79
E16.5 R=0.83
P0 R=0.86
Hindbrain
E10.5 R=0.92
E11.5 R=0.80
E12.5 R=0.86
E13.5 R=0.86
E14.5 R=0.86
E15.5 R=0.84
E16.5 R=0.80
P0 R=0.85
Heart
E10.5 R=0.92
E11.5 R=0.87
E12.5 R=0.92
E13.5 R=0.89
E14.5 R=0.86
E15.5 R=0.89
E16.5 R=0.87
P0 R=0.88
Liver
E11.5 R=0.87
E12.5 R=0.88
E13.5 R=0.88
E14.5 R=0.83
E15.5 R=0.89
E16.5 R=0.84
P0 R=0.83
Craniofacial
E10.5 R=0.93
E11.5 R=0.91
E12.5 R=0.88
E13.5 R=0.88
E14.5 R=0.90
E15.5 R=0.84
Limb
E10.5 R=0.92
E11.5 R=0.88
E12.5 R=0.90
E13.5 R=0.90
E14.5 R=0.90
E15.5 R=0.83
Midbrain
E13.5 R=0.87
E14.5 R=0.83
E15.5 R=0.78
E16.5 R=0.82
P0 R=0.82
Kidney
E14.5 R=0.85
E15.5 R=0.89
E16.5 R=0.88
P0 R=0.90
Stomach
E14.5 R=0.73
E15.5 R=0.74
E16.5 R=0.84
P0 R=0.90
Lung
E14.5 R=0.85
E15.5 R=0.90
E16.5 R=0.83
P0 R=0.92
Intestine
E14.5 R=0.76
E15.5 R=0.81
E16.5 R=0.89
P0 R=0.89
−4 −2 0 2 4
e
DNA G4
ATAC-seq
DNA G4
ATAC-seq
Heart
E10.5 Old
E10.5 Old
Forebrain
E10.5 Old
E10.5 Old
Hindbrain
E10.5 Old
E10.5 Old
Liver
E11.5 Old
E11.5 Old
Kidney
E14.5 Old
E14.5 Old
Limb
E10.5 E15.5
E10.5 E15.5
Midbrain
E13.5 Old
E13.5 Old
Stomach
E14.5 Old
E14.5 Old
Lung
E14.5 Old
E14.5 Old
Intestine
E14.5 Old
E14.5 Old
Craniofacial
E10.5 E15.5
E10.5 E15.5
2
1
0
−1
−2

**Extended Data Fig. 6 DNA G4 structures are predominantly located in open chromatin and positively associated with chromatin accessibility signals throughout the lifespan of mice.**

**a**, A bar chart comparing the number of DNA G4 CUT&Tag peaks during the development of multiple tissues in mice with the number of ATAC-seq peaks at the same stage.

**b**, Left, Pearson's correlation heatmap of G4 CUT&Tag and ATAC-seq data. Right, box plot showing the distribution of genome-wide Pearson correlation coefficients between G4 CUT&Tag and ATAC-seq signals across tissue- and stage-matched samples. Each dot represents one sample pair; the box indicates the median and interquartile range, and whiskers extend to 1.5 × IQR.

**c**, Genome browser view of DNA G4 and ATAC-seq of multi-tissues in E13.5 and E16.5 (chr7:39,515,602-39,615,602, chr11:78,092,569-78,192,569; mm10) and multi-stages of kidney and limb (chr8:123,210,128-123,280,668, chr6:52,223,040-52,243,446; mm10).

**d**, Scatter plot showing the correlation between DNA G4 gene signals in non-promoter and ATAC-seq gene signals during the development of multiple tissues in mice.

**e**, Heatmap of genes shared by DNA G4 in promoter and ATAC-seq during the multi-tissue development process of mice.

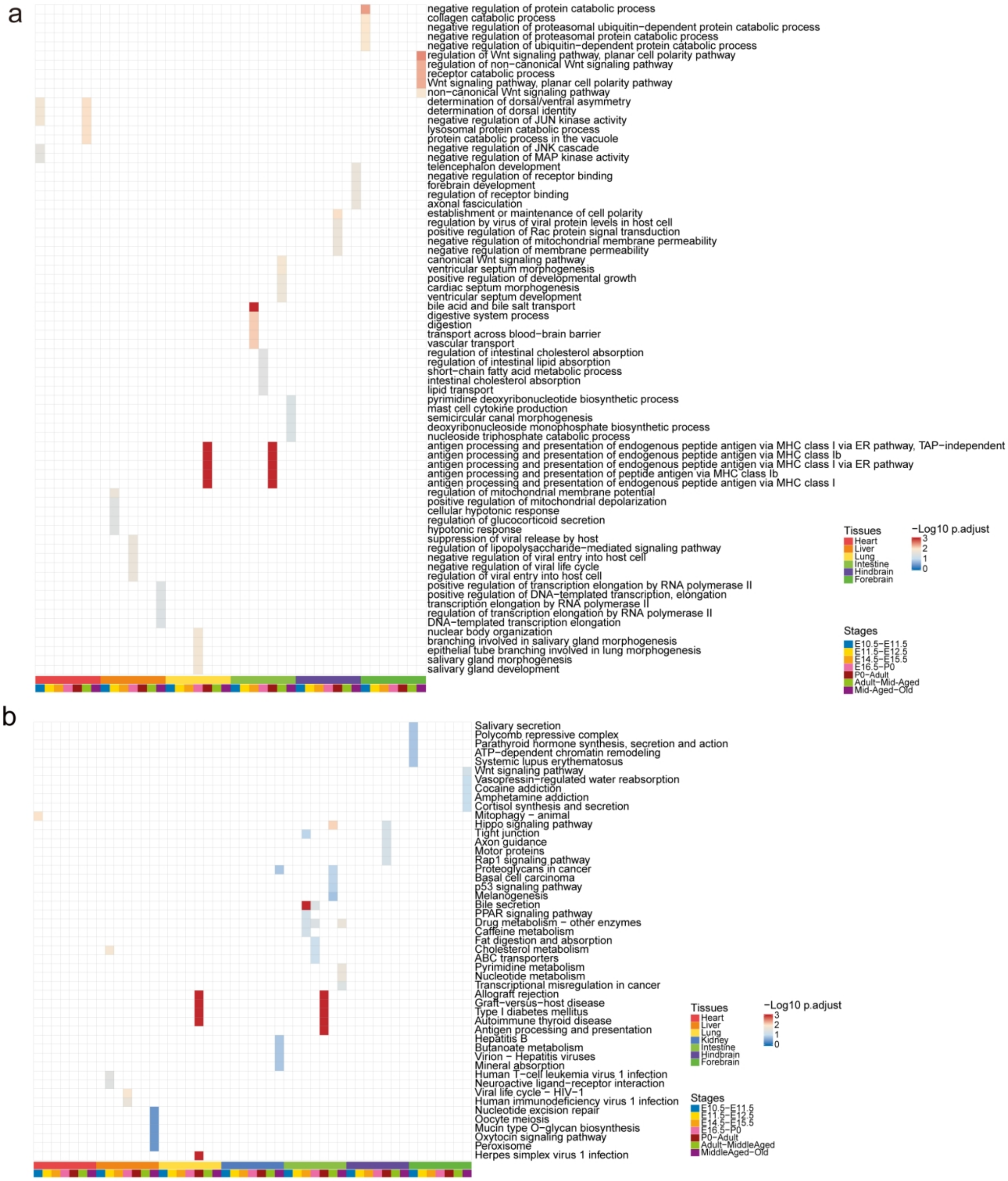


**Extended Data Fig. 7 Functional enrichment of differential G4 signals associated genes in promoter regions with increased chromatin accessibility across stages.**

**a**, Increased chromatin accessibility regions between stages show differential G4 signals associated genes in promoter regions across multiple tissues, with corresponding GO enrichment analysis.

**b**, Increased chromatin accessibility regions between stages show differential G4 signals associated genes in promoter regions across multiple tissues, with corresponding KEGG enrichment analysis.

a

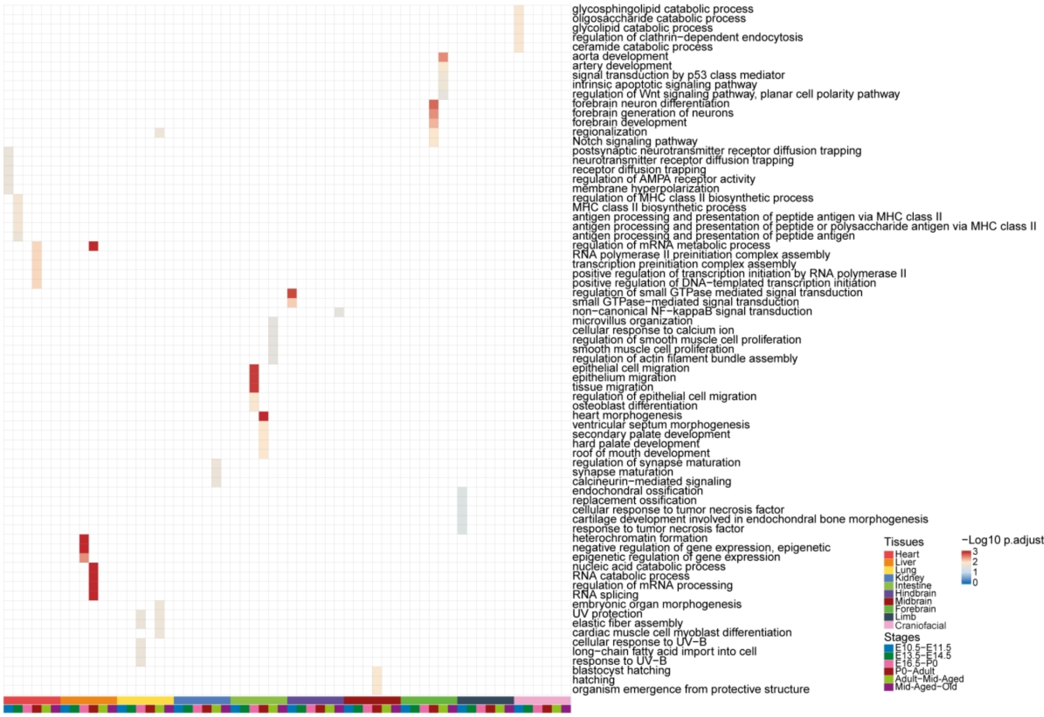


glycosphingolipid catabolic process
oligosaccharide catabolic process
glycolipid catabolic process
regulation of clathrin−dependent endocytosis
ceramide catabolic process
aorta development
artery development
signal transduction by p53 class mediator
intrinsic apoptotic signaling pathway
regulation of Wnt signaling pathway, planar cell polarity pathway
forebrain neuron differentiation
forebrain generation of neurons
forebrain development
regionalization
Notch signaling pathway
postsynaptic neurotransmitter receptor diffusion trapping
neurotransmitter receptor diffusion trapping
receptor diffusion trapping
regulation of AMPA receptor activity
membrane hyperpolarization
regulation of MHC class II biosynthetic process
MHC class II biosynthetic process
antigen processing and presentation of peptide antigen via MHC class II
antigen processing and presentation of peptide or polysaccharide antigen via MHC class II
antigen processing and presentation of peptide antigen
regulation of mRNA metabolic process
RNA polymerase II preinitiation complex assembly
transcription preinitiation complex assembly
positive regulation of transcription initiation by RNA polymerase II
positive regulation of DNA−templated transcription initiation
regulation of small GTPase mediated signal transduction
small GTPase−mediated signal transduction
non−canonical NF−kappaB signal transduction
microvillus organization
cellular response to calcium ion
regulation of smooth muscle cell proliferation
smooth muscle cell proliferation
regulation of actin filament bundle assembly
epithelial cell migration
epithelium migration
tissue migration
regulation of epithelial cell migration
osteoblast differentiation
heart morphogenesis
ventricular septum morphogenesis
secondary palate development
hard palate development
roof of mouth development
regulation of synapse maturation
synapse maturation
calcineurin−mediated signaling
endochondral ossification
replacement ossification
cellular response to tumor necrosis factor
cartilage development involved in endochondral bone morphogenesis
response to tumor necrosis factor
heterochromatin formation
negative regulation of gene expression, epigenetic
epigenetic regulation of gene expression
nucleic acid catabolic process
RNA catabolic process
regulation of mRNA processing
RNA splicing
embryonic organ morphogenesis
UV protection
elastic fiber assembly
cardiac muscle cell myoblast differentiation
cellular response to UV−B
long−chain fatty acid import into cell
response to UV−B
blastocyst hatching
hatching
organism emergence from protective structure
Tissues
Heart
Liver
Lung
Kidney
Intestine
Hindbrain
Midbrain
Forebrain
Limb
Craniofacial
Stages
E10.5−E11.5
E13.5−E14.5
E16.5−P0
P0−Adult
Adult−Mid−Aged
Mid−Aged−Old
−Log10 p.adjust
3
2
1
0


b

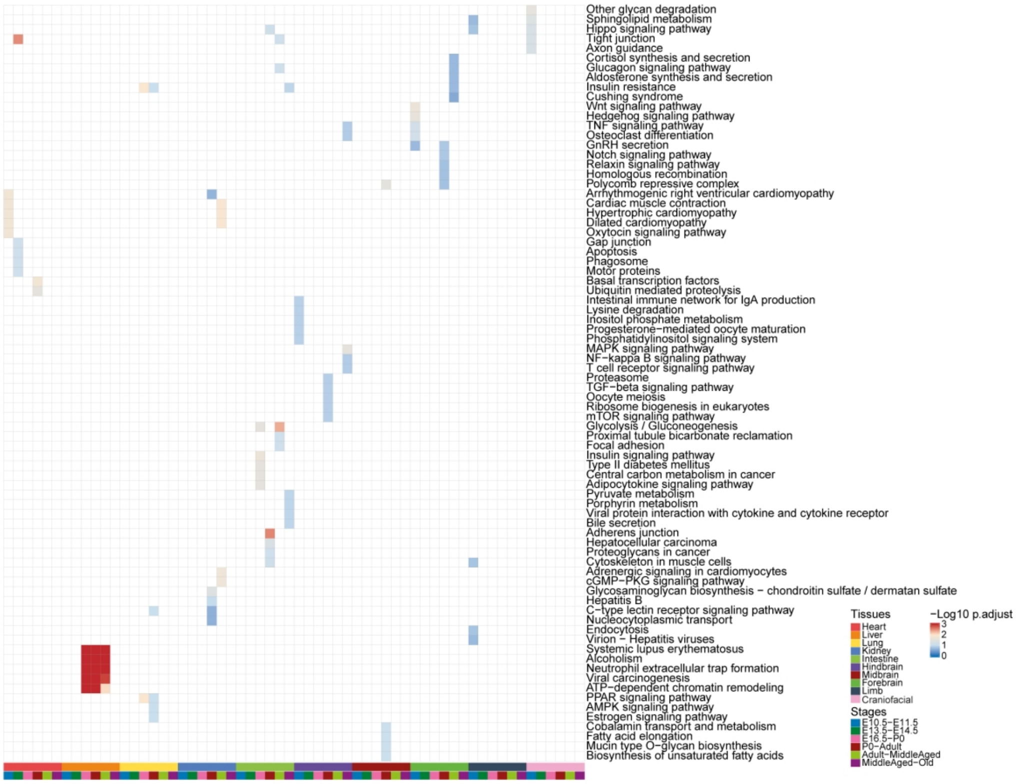


Other glycan degradation
Sphingolipid metabolism
Hippo signaling pathway
Tight junction
Axon guidance
Cortisol synthesis and secretion
Glucagon signaling pathway
Aldosterone synthesis and secretion
Insulin resistance
Cushing syndrome
Wnt signaling pathway
Hedgehog signaling pathway
TNF signaling pathway
Osteoclast differentiation
GnRH secretion
Notch signaling pathway
Relaxin signaling pathway
Homologous recombination
Polycomb repressive complex
Arrhythmogenic right ventricular cardiomyopathy
Cardiac muscle contraction
Hypertrophic cardiomyopathy
Dilated cardiomyopathy
Oxytocin signaling pathway
Gap junction
Apoptosis
Phagosome
Motor proteins
Basal transcription factors
Ubiquitin mediated proteolysis
Intestinal immune network for IgA production
Lysine degradation
Inositol phosphate metabolism
Progesterone−mediated oocyte maturation
Phosphatidylinositol signaling system
MAPK signaling pathway
NF−kappa B signaling pathway
T cell receptor signaling pathway
Proteasome
TGF−beta signaling pathway
Oocyte meiosis
Ribosome biogenesis in eukaryotes
mTOR signaling pathway
Glycolysis / Gluconeogenesis
Proximal tubule bicarbonate reclamation
Focal adhesion
Insulin signaling pathway
Type II diabetes mellitus
Central carbon metabolism in cancer
Adipocytokine signaling pathway
Pyruvate metabolism
Porphyrin metabolism
Viral protein interaction with cytokine and cytokine receptor
Bile secretion
Adherens junction
Hepatocellular carcinoma
Proteoglycans in cancer
Cytoskeleton in muscle cells
Adrenergic signaling in cardiomyocytes
cGMP−PKG signaling pathway
Glycosaminoglycan biosynthesis − chondroitin sulfate / dermatan sulfate
Hepatitis B
C−type lectin receptor signaling pathway
Nucleocytoplasmic transport
Endocytosis
Virion − Hepatitis viruses
Systemic lupus erythematosus
Alcoholism
Neutrophil extracellular trap formation
Viral carcinogenesis
ATP−dependent chromatin remodeling
PPAR signaling pathway
AMPK signaling pathway
Estrogen signaling pathway
Cobalamin transport and metabolism
Fatty acid elongation
Mucin type O−glycan biosynthesis
Biosynthesis of unsaturated fatty acids
Tissues
Heart
Liver
Lung
Kidney
Intestine
Hindbrain
Midbrain
Forebrain
Limb
Craniofacial
Stages
E10.5−E11.5
E13.5−E14.5
E16.5−P0
P0−Adult
Adult−MiddleAged
MiddleAged−Old
−Log10 p.adjust
3
2
1
0

**Extended Data Fig. 8 Functional enrichment of differential G4 signals associated genes in promoter regions with decreased chromatin accessibility across stages.**

**a**, Decreased chromatin accessibility regions between stages show differential G4 signals associated genes in promoter regions across multiple tissues, with corresponding GO enrichment analysis.

**b**, Decreased chromatin accessibility regions between stages show differential G4 signals associated genes in promoter regions across multiple tissues, with corresponding KEGG enrichment analysis.

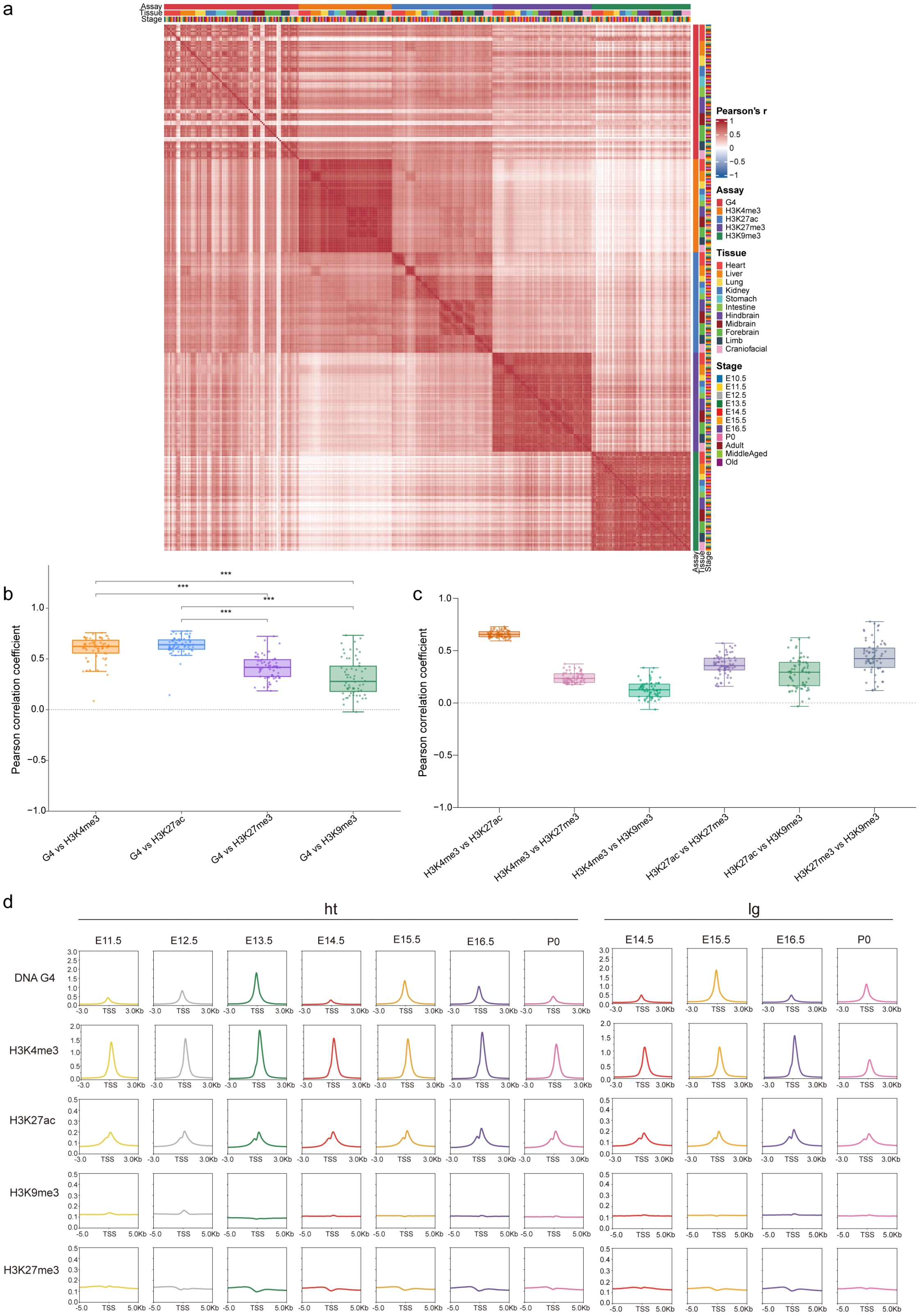

a
Assay
Tissue
Stage
Pearson's r
1
0.5
0
−0.5
−1
Assay
G4
H3K4me3
H3K27ac
H3K27me3
H3K9me3
Tissue
Heart
Liver
Lung
Kidney
Stomach
Intestine
Hindbrain
Midbrain
Forebrain
Limb
Craniofacial
Stage
E10.5
E11.5
E12.5
E13.5
E14.5
E15.5
E16.5
P0
Adult
MiddleAged
Old
Assay
Tissue
Stage
b
Pearson correlation coefficient
1.0
0.5
0.0
−0.5
−1.0
***
***
***
***
G4 vs H3K4me3
G4 vs H3K27ac
G4 vs H3K27me3
G4 vs H3K9me3
c
Pearson correlation coefficient
1.0
0.5
0.0
−0.5
−1.0
H3K4me3 vs H3K27ac
H3K4me3 vs H3K27me3
H3K4me3 vs H3K9me3
H3K27ac vs H3K27me3
H3K27ac vs H3K9me3
H3K27me3 vs H3K9me3
d
ht
E11.5 E12.5 E13.5 E14.5 E15.5 E16.5 P0
lg
E14.5 E15.5 E16.5 P0
DNA G4
3.0 2.5 2.0 1.5 1.0 0.5 0.0
-3.0 TSS 3.0Kb
H3K4me3
2.0 1.5 1.0 0.5 0.0
-3.0 TSS 3.0Kb
H3K27ac
0.5 0.4 0.3 0.2 0.1 0.0
-3.0 TSS 3.0Kb
H3K9me3
0.5 0.4 0.3 0.2 0.1 0.0
-5.0 TSS 5.0Kb
H3K27me3
0.5 0.4 0.3 0.2 0.1 0.0
-5.0 TSS 5.0Kb

**Extended Data Fig. 9 Global correlation of DNA G4 with histone modification marks and their enrichment dynamics at TSS during mouse heart and lung development.**

**a**, The Pearson correlations of all DNA G4 data and four histone modification marks among tissues based on the normalized signal in 10 kb windows stepped across the whole genome.

**b**, Correlation of G4 signals with histone marks. Box plots showing genome-wide Pearson correlation coefficients between G4 CUT&Tag signals and the indicated histone marks (H3K4me3, H3K27ac, H3K27me3 and H3K9me3) across tissue- and stage-matched samples. Each point represents one sample. Boxes indicate the median and interquartile range, and whiskers extend to 1.5 × IQR. G4 signals correlate significantly more strongly with active marks (H3K4me3 and H3K27ac) than with repressive marks (H3K27me3 and H3K9me3). Statistical significance was determined by two-tailed Wilcoxon rank-sum test; $***P < 0.001$.

**c**, Box plots showing pairwise genome-wide Pearson correlation coefficients between the indicated histone marks across the same matched samples; each point represents one sample.

**d**, The DNA G4 and histone modification marks (H3K4me3, H3K27ac, H3K9me3 and H3K27me3) TSS signal enrichment line chart during the development of heart and lung in mice.

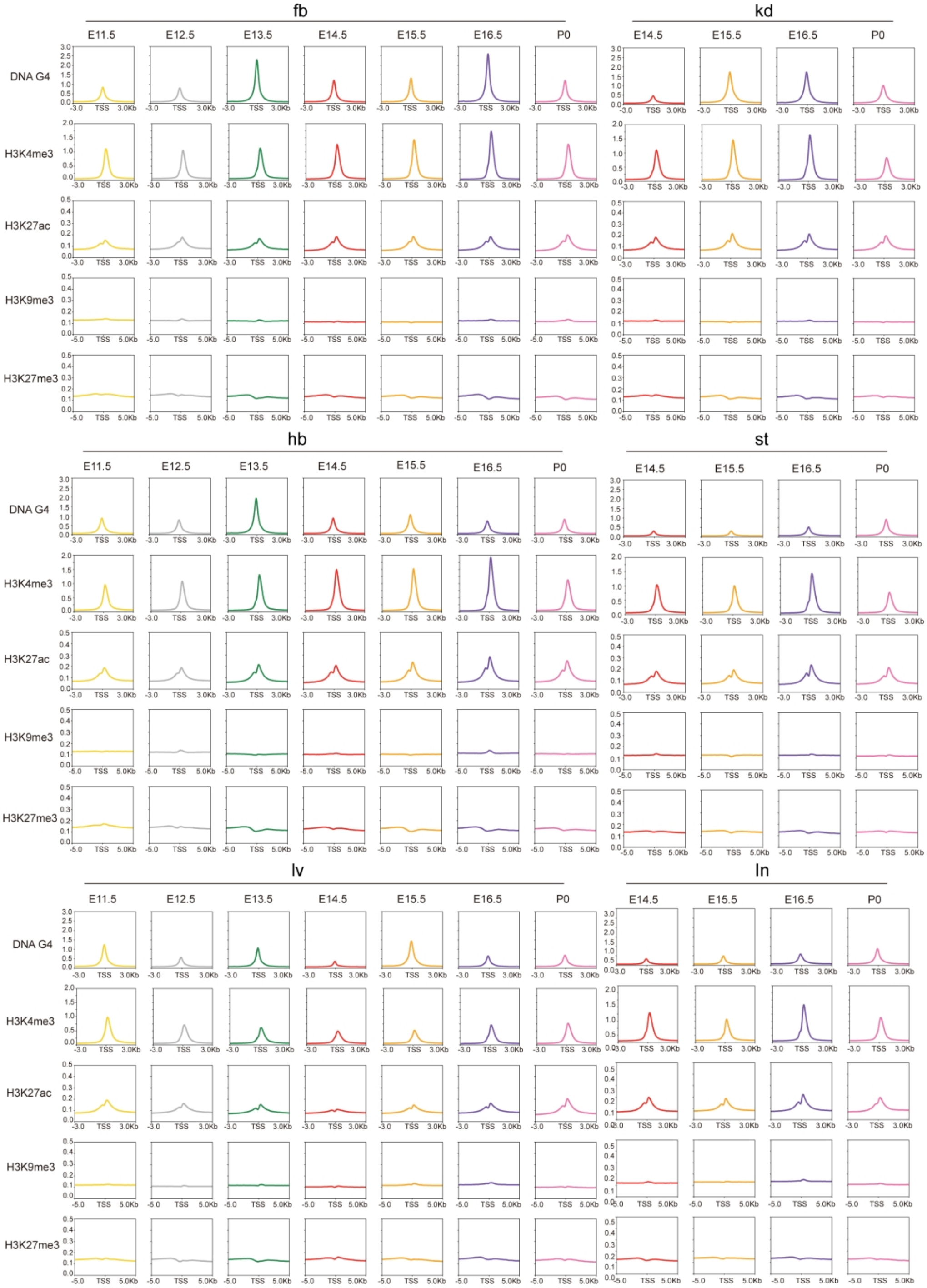


**Extended Data Fig. 10 The DNA G4 and histone modification marks (H3K4me3, H3K27ac, H3K9me3 and H3K27me3) TSS signal enrichment line chart during the development of forebrain, kidney, hindbrain, stomach, liver, and intestine in mice.**

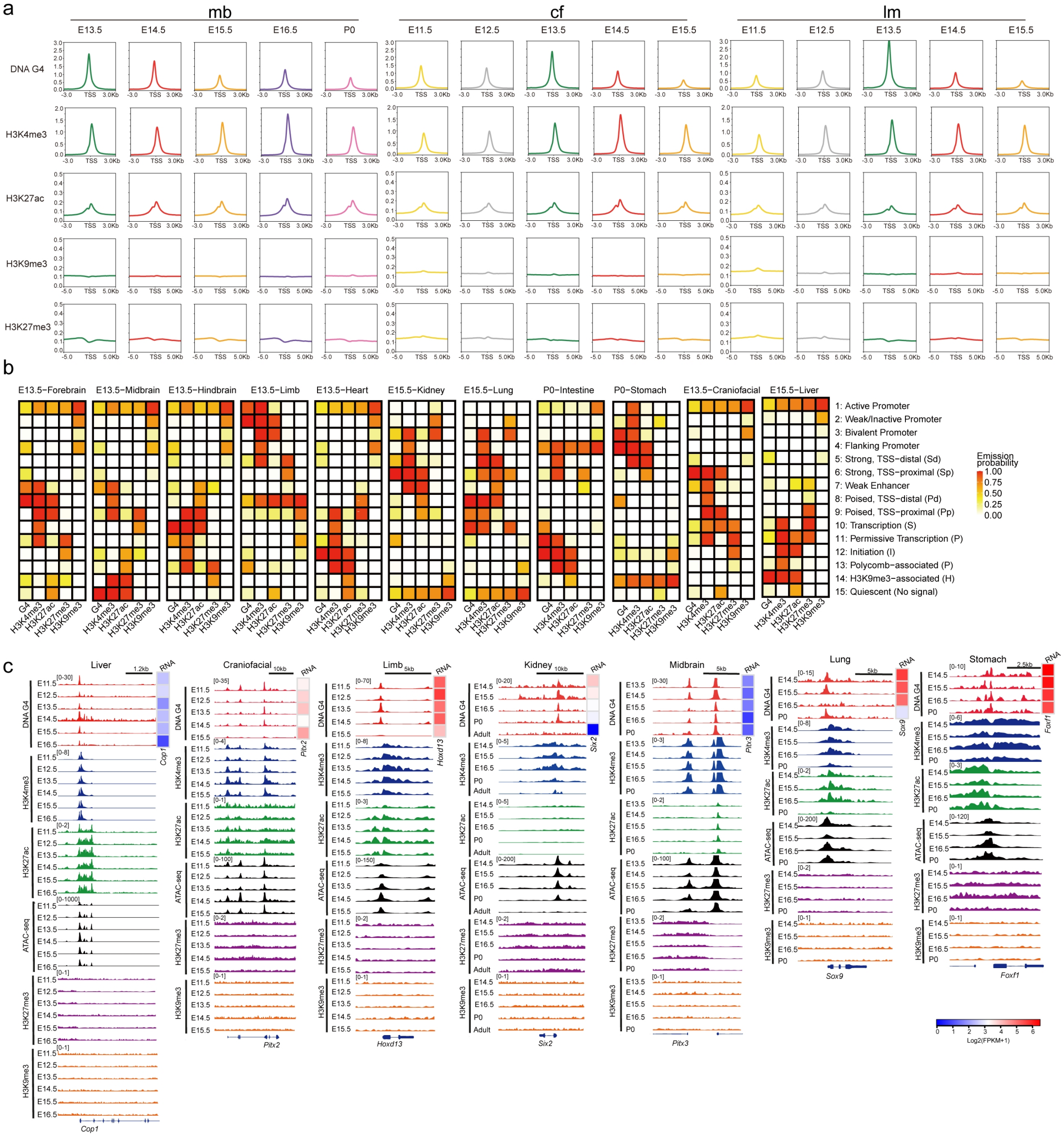


**Extended Data Fig. 11 Developmental dynamics and chromatin state characterization of DNA G4 and histone modifications across multiple mouse tissues.**

**a,** The DNA G4 and histone modification marks (H3K4me3, H3K27ac, H3K9me3 and H3K27me3) TSS signal enrichment line chart during the development of midbrain, craniofacial and limb in mice.

**b**, Emission probabilities of DNA G4 and histone modifications across 15 chromatin states identified by ChromHMM.

**c**, G4 CUT&Tag peaks (red) were called from two biological replicates of C57BL/6 mouse liver, craniofacial, limb, kidney, midbrain, lung, and stomach (merged tracks shown). Corresponding enrichment signals for four histone modifications (H3K4me3,

H3K27ac, H3K9me3 and H3K27me3) and ATAC-seq (black) are displayed below the G4 track for tissue-specific developmental genes.

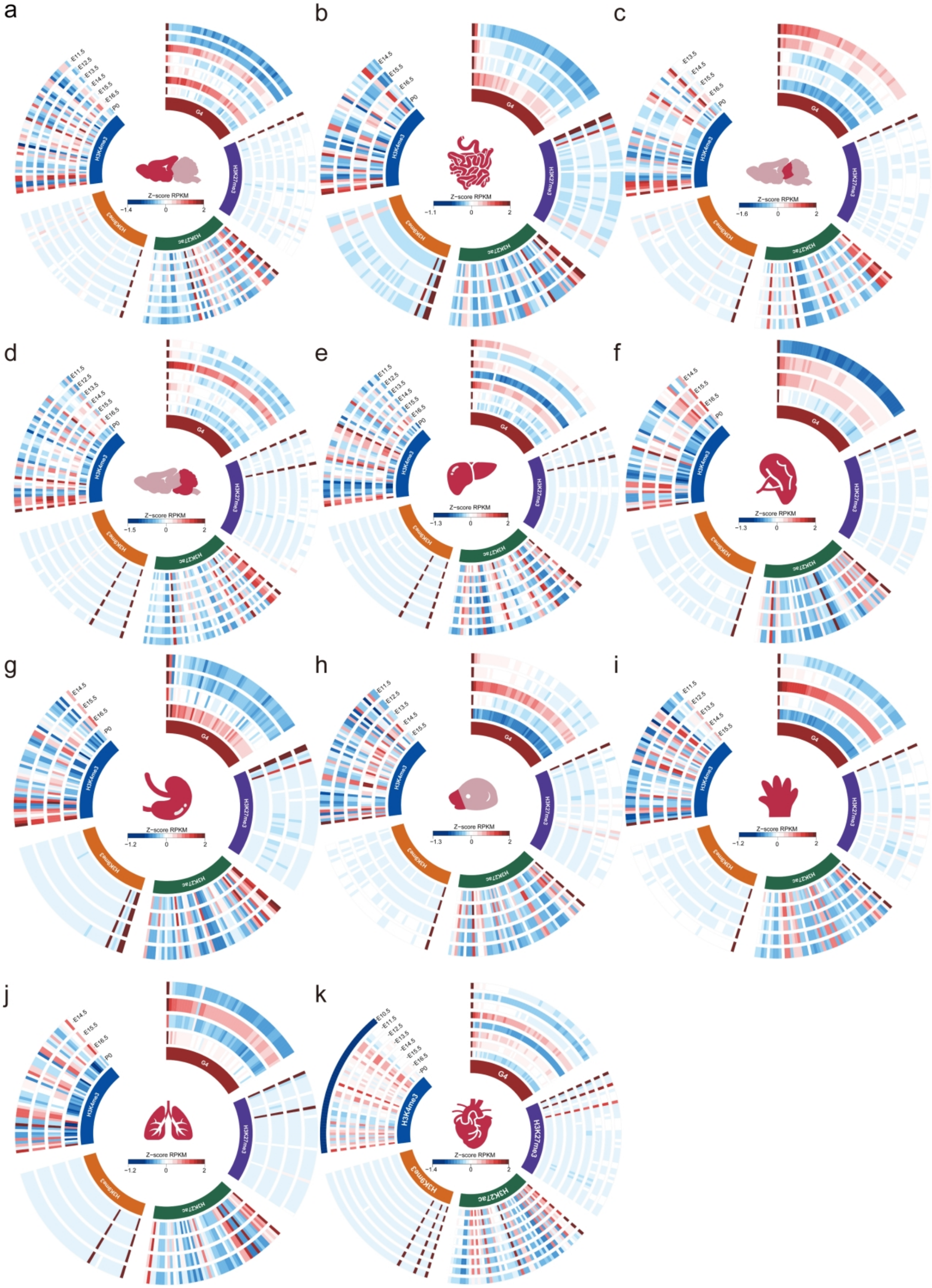


a
E11.5
E12.5
E13.5
E14.5
E15.5
E16.5
P0
G4
H3K4me3
H3K27me3
H3K9me3
H3K27ac
Z-score RPKM
−1.4 0 2

b
E14.5
E15.5
E16.5
P0
G4
H3K4me3
H3K27me3
H3K9me3
H3K27ac
Z-score RPKM
−1.1 0 2

c
E13.5
E14.5
E15.5
E16.5
P0
G4
H3K4me3
H3K27me3
H3K9me3
H3K27ac
Z-score RPKM
−1.6 0 2

d
E11.5
E12.5
E13.5
E14.5
E15.5
E16.5
P0
G4
H3K4me3
H3K27me3
H3K9me3
H3K27ac
Z-score RPKM
−1.5 0 2

e
E11.5
E12.5
E13.5
E14.5
E15.5
E16.5
P0
G4
H3K4me3
H3K27me3
H3K9me3
H3K27ac
Z-score RPKM
−1.3 0 2

f
E14.5
E15.5
E16.5
P0
G4
H3K4me3
H3K27me3
H3K9me3
H3K27ac
Z-score RPKM
−1.3 0 2

g
E14.5
E15.5
E16.5
P0
G4
H3K4me3
H3K27me3
H3K9me3
H3K27ac
Z-score RPKM
−1.2 0 2

h
E11.5
E12.5
E13.5
E14.5
E15.5
G4
H3K4me3
H3K27me3
H3K9me3
H3K27ac
Z-score RPKM
−1.3 0 2

i
E11.5
E12.5
E13.5
E14.5
E15.5
G4
H3K4me3
H3K27me3
H3K9me3
H3K27ac
Z-score RPKM
−1.2 0 2

j
E14.5
E15.5
E16.5
P0
G4
H3K4me3
H3K27me3
H3K9me3
H3K27ac
Z-score RPKM
−1.2 0 2

k
E10.5
E11.5
E12.5
E13.5
E14.5
E15.5
E16.5
P0
G4
H3K4me3
H3K27me3
H3K9me3
H3K27ac
Z-score RPKM
−1.4 0 2

**Extended Data Fig. 12 Heatmap of the top 50 shared genes marked by DNA G4 and histone modifications across 11 mouse tissues.**
**a-k**, The heatmap of top50 shared genes of DNA G4 and histone modification marks (H3K4me3, H3K27ac, H3K9me3 and H3K27me3) of mice in forebrain, intestine, midbrain, hindbrain, liver, kidney, stomach, craniofacial region, limb, lung and heart.

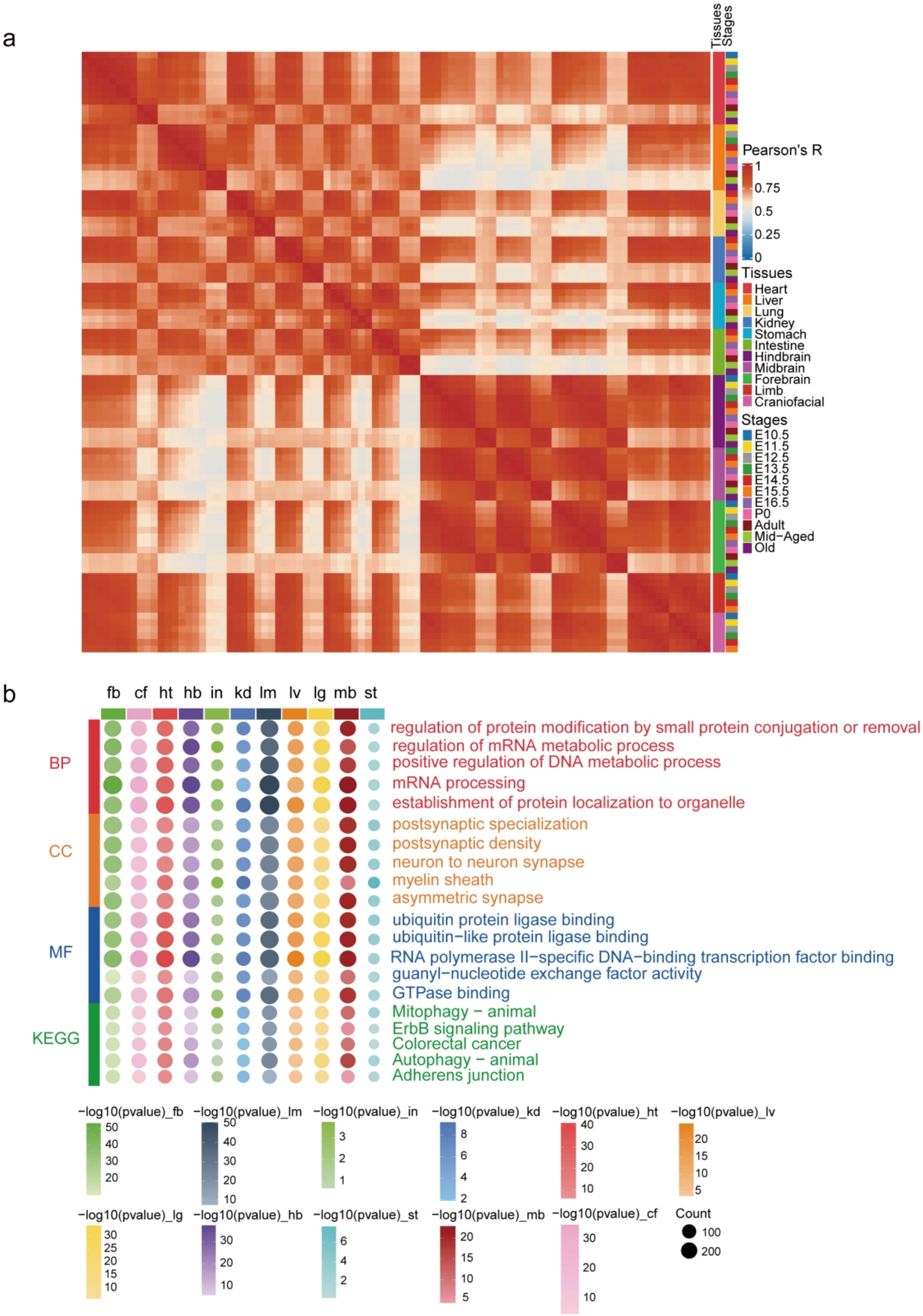

a
Tissues
Stages
Pearson's R
1
0.75
0.5
0.25
0
Tissues
Heart
Liver
Lung
Kidney
Stomach
Intestine
Hindbrain
Midbrain
Forebrain
Limb
Craniofacial
Stages
E10.5
E11.5
E12.5
E13.5
E14.5
E15.5
E16.5
P0
Adult
Mid−Aged
Old
b
fb cf ht hb in kd lm lv lg mb st
BP
regulation of protein modification by small protein conjugation or removal
regulation of mRNA metabolic process
positive regulation of DNA metabolic process
mRNA processing
establishment of protein localization to organelle
CC
postsynaptic specialization
postsynaptic density
neuron to neuron synapse
myelin sheath
asymmetric synapse
MF
ubiquitin protein ligase binding
ubiquitin−like protein ligase binding
RNA polymerase II−specific DNA−binding transcription factor binding
guanyl−nucleotide exchange factor activity
GTPase binding
KEGG
Mitophagy − animal
ErbB signaling pathway
Colorectal cancer
Autophagy − animal
Adherens junction
−log10(pvalue)_fb
50
40
30
20
−log10(pvalue)_lm
50
40
30
20
10
−log10(pvalue)_in
3
2
1
−log10(pvalue)_kd
8
6
4
2
−log10(pvalue)_ht
40
30
20
10
−log10(pvalue)_lv
20
15
10
5
−log10(pvalue)_lg
30
25
20
15
10
−log10(pvalue)_hb
30
20
10
−log10(pvalue)_st
6
4
2
−log10(pvalue)_mb
20
15
10
5
−log10(pvalue)_cf
30
20
10
Count
100
200

**Extended Data Fig. 13 Global RNA-seq correlation among samples and GO/KEGG enrichment analysis of DNA G4 in promoter regions between adjacent developmental stages for each tissue.**

**a**, Correlation heatmaps of all RNA-seq data.

**b**, GO and KEGG enrichment analysis of DNA G4 in the promoter regions of adjacent stages of each tissue.

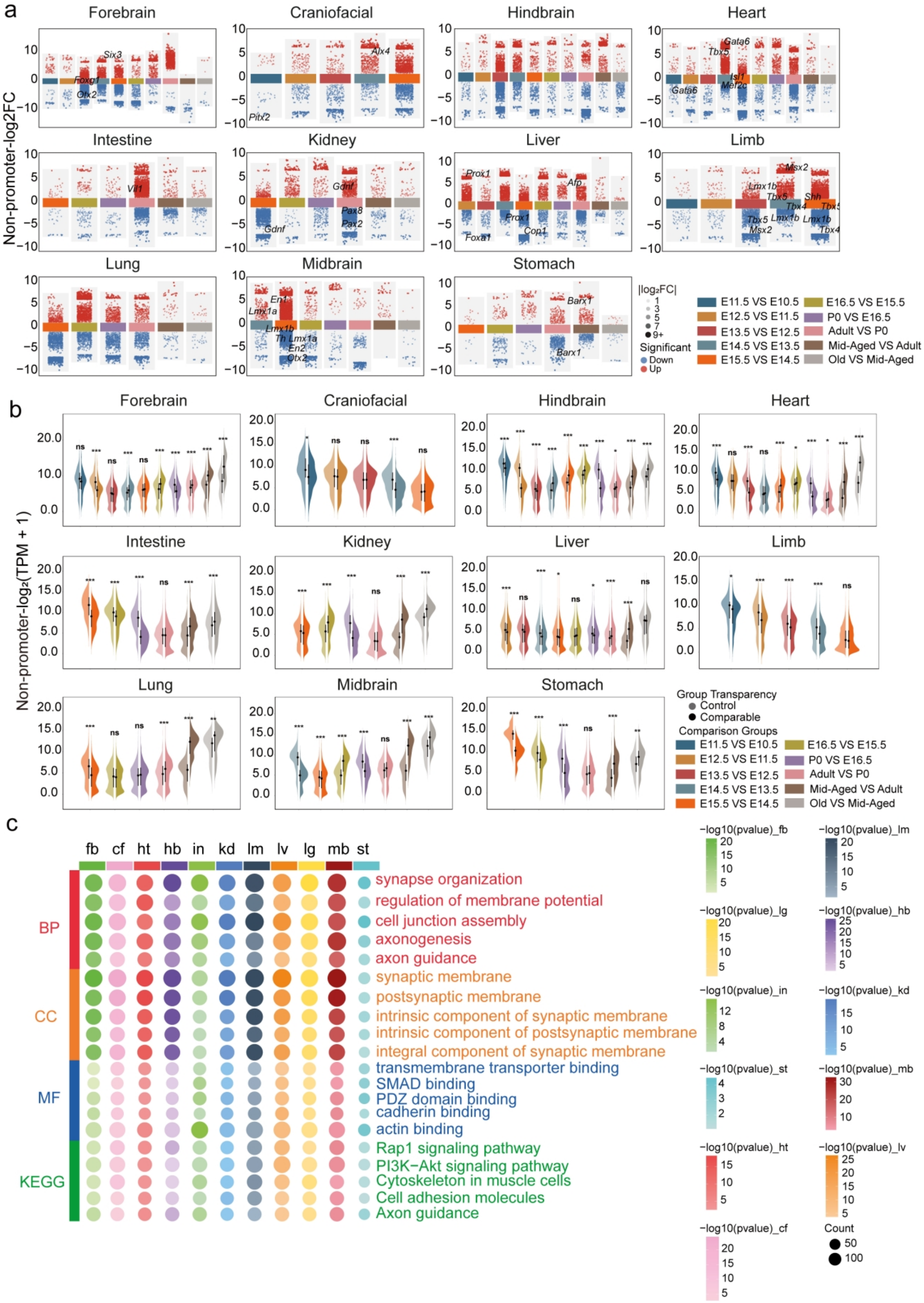

a
Non-promoter-log2FC
Forebrain
10
0
−10
Six3
Foxg1
Otx2
Craniofacial
10
5
0
−5
−10
Alx4
Pitx2
Hindbrain
10
5
0
−5
−10
Heart
10
5
0
−5
−10
Gata6
Tbx5
Isl1
Mef2c
Gata6
Intestine
10
5
0
−5
−10
Vil1
Kidney
10
5
0
−5
−10
Gdnf
Pax8
Pax2
Gdnf
Liver
10
5
0
−5
−10
Prox1
Afp
Prox1
Cop1
Foxa1
Limb
10
5
0
−5
−10
Msx2
Lmx1b
Tbx5
Shh
Tbx4
Tbx5
Tbx5
Lmx1b
Lmx1b
Msx2
Tbx4
Lung
10
5
0
−5
−10
Midbrain
10
5
0
−5
−10
En1
Lmx1a
Lmx1b
Th
Lmx1a
En2
Otx2
Stomach
10
5
0
−5
−10
Barx1
Barx1
|$log_2$FC|
1
3
5
7
9+
Significant
Down
Up
E11.5 VS E10.5
E12.5 VS E11.5
E13.5 VS E12.5
E14.5 VS E13.5
E15.5 VS E14.5
E16.5 VS E15.5
P0 VS E16.5
Adult VS P0
Mid-Aged VS Adult
Old VS Mid-Aged
b
Non-promoter-$log_2$(TPM + 1)
Forebrain
20.0
10.0
0.0
ns *** ns *** ns *** *** *** *** ***
Craniofacial
20.0
15.0
10.0
5.0
0.0
* ns ns *** ns
Hindbrain
20.0
15.0
10.0
5.0
0.0
*** *** *** *** *** *** *** * *** ***
Heart
20.0
15.0
10.0
5.0
0.0
*** ns *** ns *** * *** * *** ***
Intestine
20.0
15.0
10.0
5.0
0.0
*** *** *** ns *** ***
Kidney
20.0
15.0
10.0
5.0
0.0
*** *** *** ns *** ***
Liver
20.0
15.0
10.0
5.0
0.0
*** ns *** * ns * *** *** ns
Limb
20.0
15.0
10.0
5.0
0.0
* *** *** *** ns
Lung
20.0
15.0
10.0
5.0
0.0
*** ns ns *** *** **
Midbrain
20.0
15.0
10.0
5.0
0.0
*** *** *** *** ns *** ***
Stomach
20.0
15.0
10.0
5.0
0.0
*** *** *** ns *** **
Group Transparency
Control
Comparable
Comparison Groups
E11.5 VS E10.5
E12.5 VS E11.5
E13.5 VS E12.5
E14.5 VS E13.5
E15.5 VS E14.5
E16.5 VS E15.5
P0 VS E16.5
Adult VS P0
Mid-Aged VS Adult
Old VS Mid-Aged
c
fb cf ht hb in kd lm lv lg mb st
BP
synapse organization
regulation of membrane potential
cell junction assembly
axonogenesis
axon guidance
CC
synaptic membrane
postsynaptic membrane
intrinsic component of synaptic membrane
intrinsic component of postsynaptic membrane
integral component of synaptic membrane
MF
transmembrane transporter binding
SMAD binding
PDZ domain binding
cadherin binding
actin binding
KEGG
Rap1 signaling pathway
PI3K−Akt signaling pathway
Cytoskeleton in muscle cells
Cell adhesion molecules
Axon guidance
−log10(pvalue)_fb
20
15
10
5
−log10(pvalue)_lm
20
15
10
5
−log10(pvalue)_lg
20
15
10
5
−log10(pvalue)_hb
25
20
15
10
5
−log10(pvalue)_in
12
8
4
−log10(pvalue)_kd
15
10
5
−log10(pvalue)_st
4
3
2
−log10(pvalue)_mb
30
20
10
−log10(pvalue)_ht
15
10
5
−log10(pvalue)_lv
25
20
15
10
5
−log10(pvalue)_cf
20
15
10
5
Count
50
100

**Extended Data Fig. 14 DNA G4 structures contribute to the spatiotemporal expression of genes during mouse embryonic development in non-promoter regions.**

**a**, Volcano plot of DNA G4 differences in non-promoter regions of adjacent stages of each tissue.

**b**, Violin plot of differential expression of DNA G4 associated genes in non-promoter regions of adjacent stages of each tissue.

**c**, GO and KEGG enrichment analysis of DNA G4 associated genes in non-promoter regions of adjacent stages of each tissue.

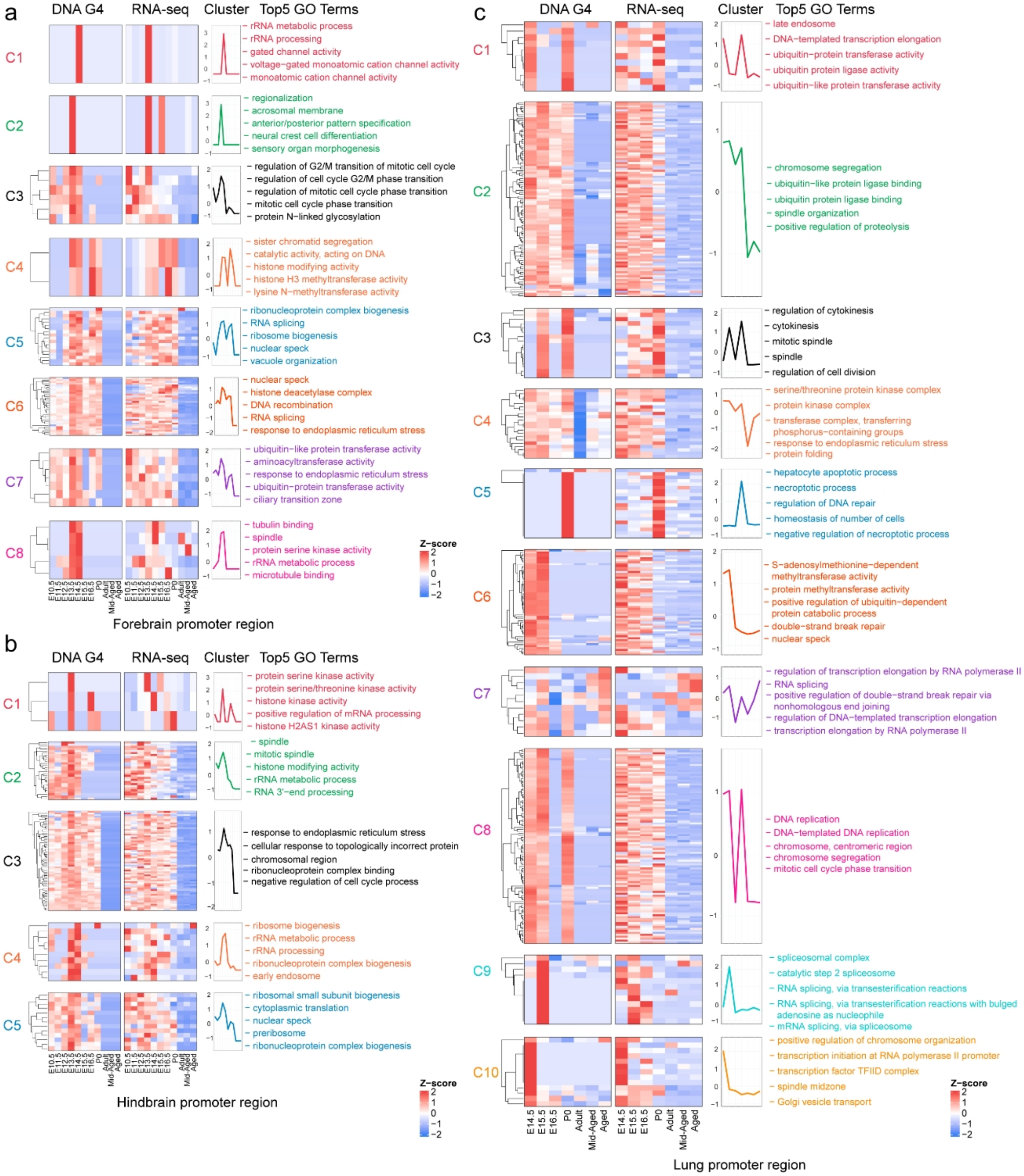

a
DNA G4
RNA-seq
Cluster
Top5 GO Terms
C1
rRNA metabolic process
rRNA processing
gated channel activity
voltage−gated monoatomic cation channel activity
monoatomic cation channel activity
C2
regionalization
acrosomal membrane
anterior/posterior pattern specification
neural crest cell differentiation
sensory organ morphogenesis
C3
regulation of G2/M transition of mitotic cell cycle
regulation of cell cycle G2/M phase transition
regulation of mitotic cell cycle phase transition
mitotic cell cycle phase transition
protein N−linked glycosylation
C4
sister chromatid segregation
catalytic activity, acting on DNA
histone modifying activity
histone H3 methyltransferase activity
lysine N−methyltransferase activity
C5
ribonucleoprotein complex biogenesis
RNA splicing
ribosome biogenesis
nuclear speck
vacuole organization
C6
nuclear speck
histone deacetylase complex
DNA recombination
RNA splicing
response to endoplasmic reticulum stress
C7
ubiquitin−like protein transferase activity
aminoacyltransferase activity
response to endoplasmic reticulum stress
ubiquitin−protein transferase activity
ciliary transition zone
C8
tubulin binding
spindle
protein serine kinase activity
rRNA metabolic process
microtubule binding
E10.5 E11.5 E12.5 E13.5 E14.5 E15.5 E16.5 P0 Adult Mid-Aged Aged
E10.5 E11.5 E12.5 E13.5 E14.5 E15.5 E16.5 P0 Adult Mid-Aged Aged
Z−score
2 1 0 −1 −2
Forebrain promoter region
b
DNA G4
RNA-seq
Cluster
Top5 GO Terms
C1
protein serine kinase activity
protein serine/threonine kinase activity
histone kinase activity
positive regulation of mRNA processing
histone H2AS1 kinase activity
C2
spindle
mitotic spindle
histone modifying activity
rRNA metabolic process
RNA 3'−end processing
C3
response to endoplasmic reticulum stress
cellular response to topologically incorrect protein
chromosomal region
ribonucleoprotein complex binding
negative regulation of cell cycle process
C4
ribosome biogenesis
rRNA metabolic process
rRNA processing
ribonucleoprotein complex biogenesis
early endosome
C5
ribosomal small subunit biogenesis
cytoplasmic translation
nuclear speck
preribosome
ribonucleoprotein complex biogenesis
E10.5 E11.5 E12.5 E13.5 E14.5 E15.5 E16.5 P0 Adult Mid-Aged Aged
E10.5 E11.5 E12.5 E13.5 E14.5 E15.5 E16.5 P0 Adult Mid-Aged Aged
Z−score
2 1 0 −1 −2
Hindbrain promoter region
c
DNA G4
RNA-seq
Cluster
Top5 GO Terms
C1
late endosome
DNA−templated transcription elongation
ubiquitin−protein transferase activity
ubiquitin protein ligase activity
ubiquitin−like protein transferase activity
C2
chromosome segregation
ubiquitin−like protein ligase binding
ubiquitin protein ligase binding
spindle organization
positive regulation of proteolysis
C3
regulation of cytokinesis
cytokinesis
mitotic spindle
spindle
regulation of cell division
C4
serine/threonine protein kinase complex
protein kinase complex
transferase complex, transferring phosphorus−containing groups
response to endoplasmic reticulum stress
protein folding
C5
hepatocyte apoptotic process
necroptotic process
regulation of DNA repair
homeostasis of number of cells
negative regulation of necroptotic process
C6
S−adenosylmethionine−dependent methyltransferase activity
protein methyltransferase activity
positive regulation of ubiquitin−dependent protein catabolic process
double−strand break repair
nuclear speck
C7
regulation of transcription elongation by RNA polymerase II
RNA splicing
positive regulation of double−strand break repair via nonhomologous end joining
regulation of DNA−templated transcription elongation
transcription elongation by RNA polymerase II
C8
DNA replication
DNA−templated DNA replication
chromosome, centromeric region
chromosome segregation
mitotic cell cycle phase transition
C9
spliceosomal complex
catalytic step 2 spliceosome
RNA splicing, via transesterification reactions
RNA splicing, via transesterification reactions with bulged adenosine as nucleophile
mRNA splicing, via spliceosome
C10
positive regulation of chromosome organization
transcription initiation at RNA polymerase II promoter
transcription factor TFIID complex
spindle midzone
Golgi vesicle transport
E14.5 E15.5 E16.5 P0 Adult Mid-Aged Aged
E14.5 E15.5 E16.5 P0 Adult Mid-Aged Aged
Z−score
2 1 0 −1 −2
Lung promoter region

**Extended Data Fig. 15 Mfuzz clustering and GO enrichment of genes co-detected by DNA G4 CUT&Tag and RNA-seq in developing tissues across developmental stages.**

**a**, Heatmaps of genes shared by DNA G4 CUT&Tag and RNA-seq across different developmental stages of forebrain along with the top 5 GO Terms in promoter.

**b**, Heatmaps of genes shared by DNA G4 CUT&Tag and RNA-seq across different developmental stages of hindbrain along with the top 5 GO Terms in promoter.

**c**, Heatmaps of genes shared by DNA G4 CUT&Tag and RNA-seq across different developmental stages of lung along with the top 5 GO Terms in promoter.

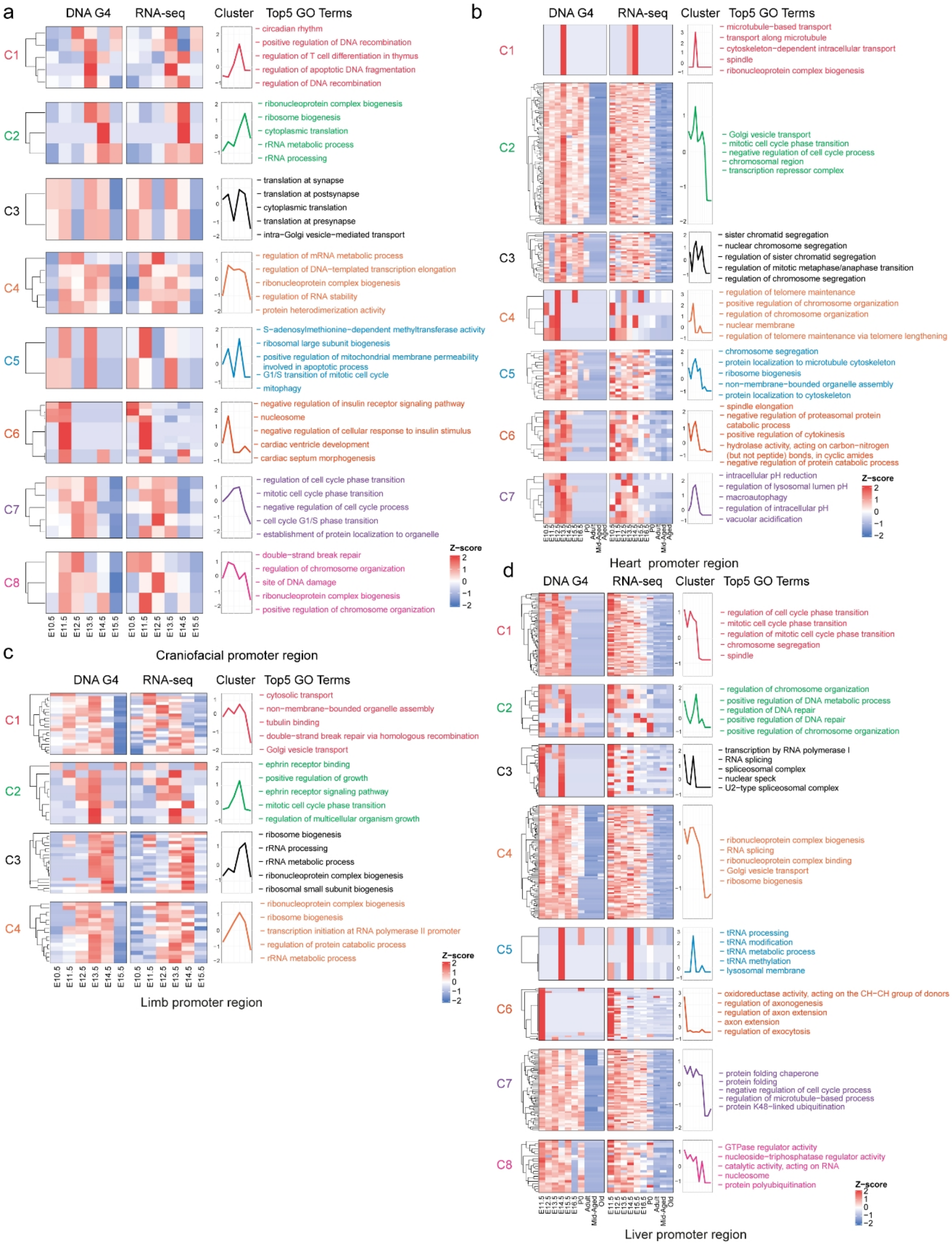

a
DNA G4
RNA-seq
Cluster
Top5 GO Terms
C1
circadian rhythm
positive regulation of DNA recombination
regulation of T cell differentiation in thymus
regulation of apoptotic DNA fragmentation
regulation of DNA recombination
C2
ribonucleoprotein complex biogenesis
ribosome biogenesis
cytoplasmic translation
rRNA metabolic process
rRNA processing
C3
translation at synapse
translation at postsynapse
cytoplasmic translation
translation at presynapse
intra−Golgi vesicle−mediated transport
C4
regulation of mRNA metabolic process
regulation of DNA−templated transcription elongation
ribonucleoprotein complex biogenesis
regulation of RNA stability
protein heterodimerization activity
C5
S−adenosylmethionine−dependent methyltransferase activity
ribosomal large subunit biogenesis
positive regulation of mitochondrial membrane permeability involved in apoptotic process
G1/S transition of mitotic cell cycle
mitophagy
C6
negative regulation of insulin receptor signaling pathway
nucleosome
negative regulation of cellular response to insulin stimulus
cardiac ventricle development
cardiac septum morphogenesis
C7
regulation of cell cycle phase transition
mitotic cell cycle phase transition
negative regulation of cell cycle process
cell cycle G1/S phase transition
establishment of protein localization to organelle
C8
double−strand break repair
regulation of chromosome organization
site of DNA damage
ribonucleoprotein complex biogenesis
positive regulation of chromosome organization
E10.5 E11.5 E12.5 E13.5 E14.5 E15.5
E10.5 E11.5 E12.5 E13.5 E14.5 E15.5
Z−score
2 1 0 −1 −2
Craniofacial promoter region
b
DNA G4
RNA-seq
Cluster
Top5 GO Terms
C1
microtubule−based transport
transport along microtubule
cytoskeleton−dependent intracellular transport
spindle
ribonucleoprotein complex biogenesis
C2
Golgi vesicle transport
mitotic cell cycle phase transition
negative regulation of cell cycle process
chromosomal region
transcription repressor complex
C3
sister chromatid segregation
nuclear chromosome segregation
regulation of sister chromatid segregation
regulation of mitotic metaphase/anaphase transition
regulation of chromosome segregation
C4
regulation of telomere maintenance
positive regulation of chromosome organization
regulation of chromosome organization
nuclear membrane
regulation of telomere maintenance via telomere lengthening
C5
chromosome segregation
protein localization to microtubule cytoskeleton
ribosome biogenesis
non−membrane−bounded organelle assembly
protein localization to cytoskeleton
C6
spindle elongation
negative regulation of proteasomal protein catabolic process
positive regulation of cytokinesis
hydrolase activity, acting on carbon−nitrogen (but not peptide) bonds, in cyclic amides
negative regulation of protein catabolic process
C7
intracellular pH reduction
regulation of lysosomal lumen pH
macroautophagy
regulation of intracellular pH
vacuolar acidification
E10.5 E11.5 E12.5 E13.5 E14.5 E15.5 E16.5 P0 Adult Mid-Aged Aged
E10.5 E11.5 E12.5 E13.5 E14.5 E15.5 E16.5 P0 Adult Mid-Aged Aged
Z−score
2 1 0 −1 −2
Heart promoter region
c
DNA G4
RNA-seq
Cluster
Top5 GO Terms
C1
cytosolic transport
non−membrane−bounded organelle assembly
tubulin binding
double−strand break repair via homologous recombination
Golgi vesicle transport
C2
ephrin receptor binding
positive regulation of growth
ephrin receptor signaling pathway
mitotic cell cycle phase transition
regulation of multicellular organism growth
C3
ribosome biogenesis
rRNA processing
rRNA metabolic process
ribonucleoprotein complex biogenesis
ribosomal small subunit biogenesis
C4
ribonucleoprotein complex biogenesis
ribosome biogenesis
transcription initiation at RNA polymerase II promoter
regulation of protein catabolic process
rRNA metabolic process
E10.5 E11.5 E12.5 E13.5 E14.5 E15.5
E10.5 E11.5 E12.5 E13.5 E14.5 E15.5
Z−score
2 1 0 −1 −2
Limb promoter region
d
DNA G4
RNA-seq
Cluster
Top5 GO Terms
C1
regulation of cell cycle phase transition
mitotic cell cycle phase transition
regulation of mitotic cell cycle phase transition
chromosome segregation
spindle
C2
regulation of chromosome organization
positive regulation of DNA metabolic process
regulation of DNA repair
positive regulation of DNA repair
positive regulation of chromosome organization
C3
transcription by RNA polymerase I
RNA splicing
spliceosomal complex
nuclear speck
U2−type spliceosomal complex
C4
ribonucleoprotein complex biogenesis
RNA splicing
ribonucleoprotein complex binding
Golgi vesicle transport
ribosome biogenesis
C5
tRNA processing
tRNA modification
tRNA metabolic process
tRNA methylation
lysosomal membrane
C6
oxidoreductase activity, acting on the CH−CH group of donors
regulation of axonogenesis
regulation of axon extension
axon extension
regulation of exocytosis
C7
protein folding chaperone
protein folding
negative regulation of cell cycle process
regulation of microtubule−based process
protein K48−linked ubiquitination
C8
GTPase regulator activity
nucleoside−triphosphatase regulator activity
catalytic activity, acting on RNA
nucleosome
protein polyubiquitination
E11.5 E12.5 E13.5 E14.5 E15.5 E16.5 P0 Adult Mid-Aged Old
E11.5 E12.5 E13.5 E14.5 E15.5 E16.5 P0 Adult Mid-Aged Old
Z−score
2 1 0 −1 −2
Liver promoter region

**Extended Data Fig. 16 Mfuzz clustering and GO enrichment of genes co-detected by DNA G4 CUT&Tag and RNA-seq in developing tissues across developmental stages.**

**a**, Heatmaps of genes shared by DNA G4 CUT&Tag and RNA-seq across different developmental stages of craniofacial along with the top 5 GO Terms in promoter.

**b**, Heatmaps of genes shared by DNA G4 CUT&Tag and RNA-seq across different developmental stages of heart along with the top 5 GO Terms in promoter.

**c**, Heatmaps of genes shared by DNA G4 CUT&Tag and RNA-seq across different developmental stages of limb along with the top 5 GO Terms in promoter.

**d**, Heatmaps of genes shared by DNA G4 CUT&Tag and RNA-seq across different developmental stages of liver along with the top 5 GO Terms in promoter.

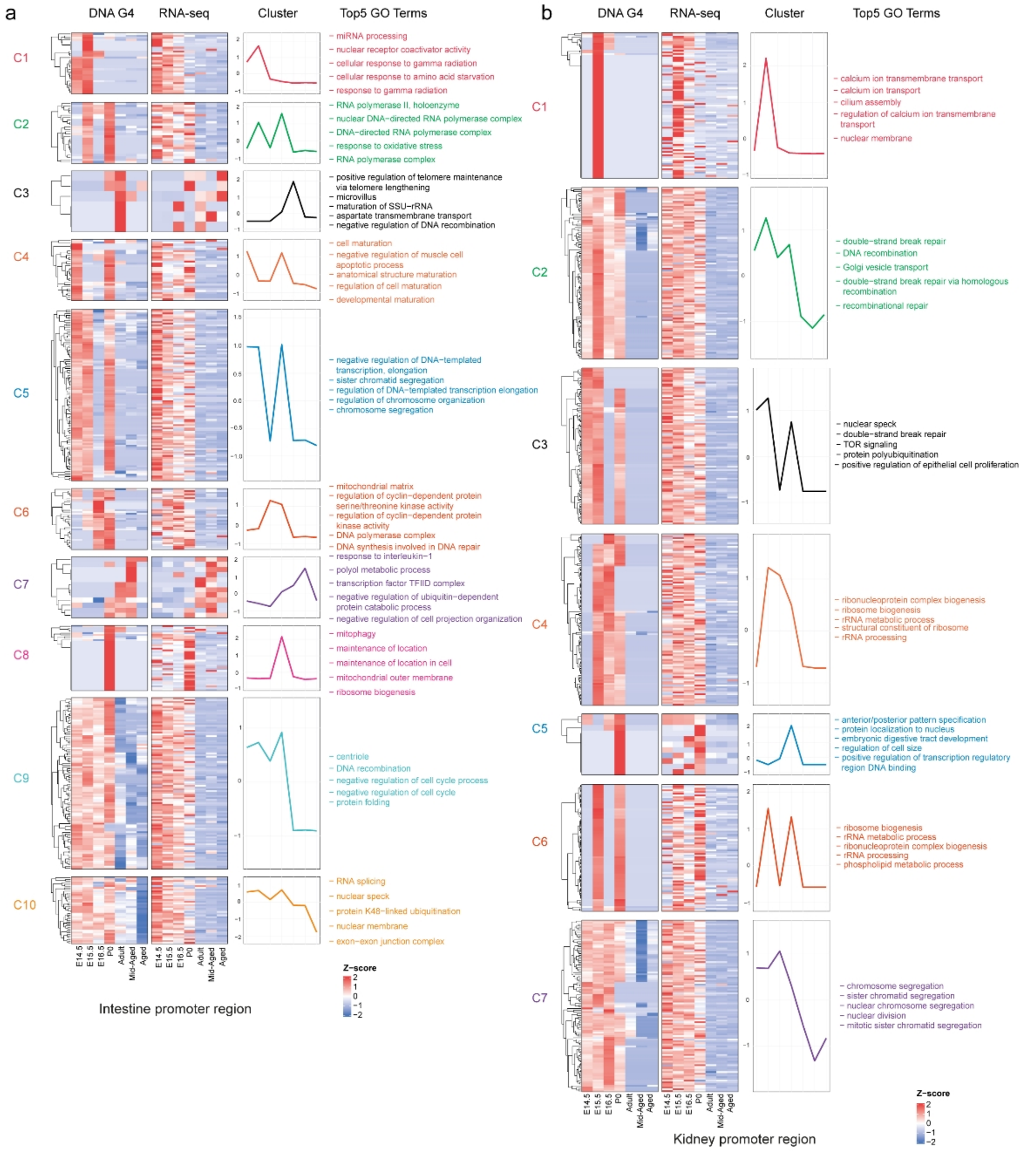


**Extended Data Fig. 17 Mfuzz clustering and GO enrichment of genes co-detected by DNA G4 CUT&Tag and RNA-seq in developing tissues across developmental stages.**

**a**, Heatmaps of genes shared by DNA G4 CUT&Tag and RNA-seq across different developmental stages of intestine along with the top 5 GO Terms in promoter.

**b**, Heatmaps of genes shared by DNA G4 CUT&Tag and RNA-seq across different developmental stages of kidney along with the top 5 GO Terms in promoter.

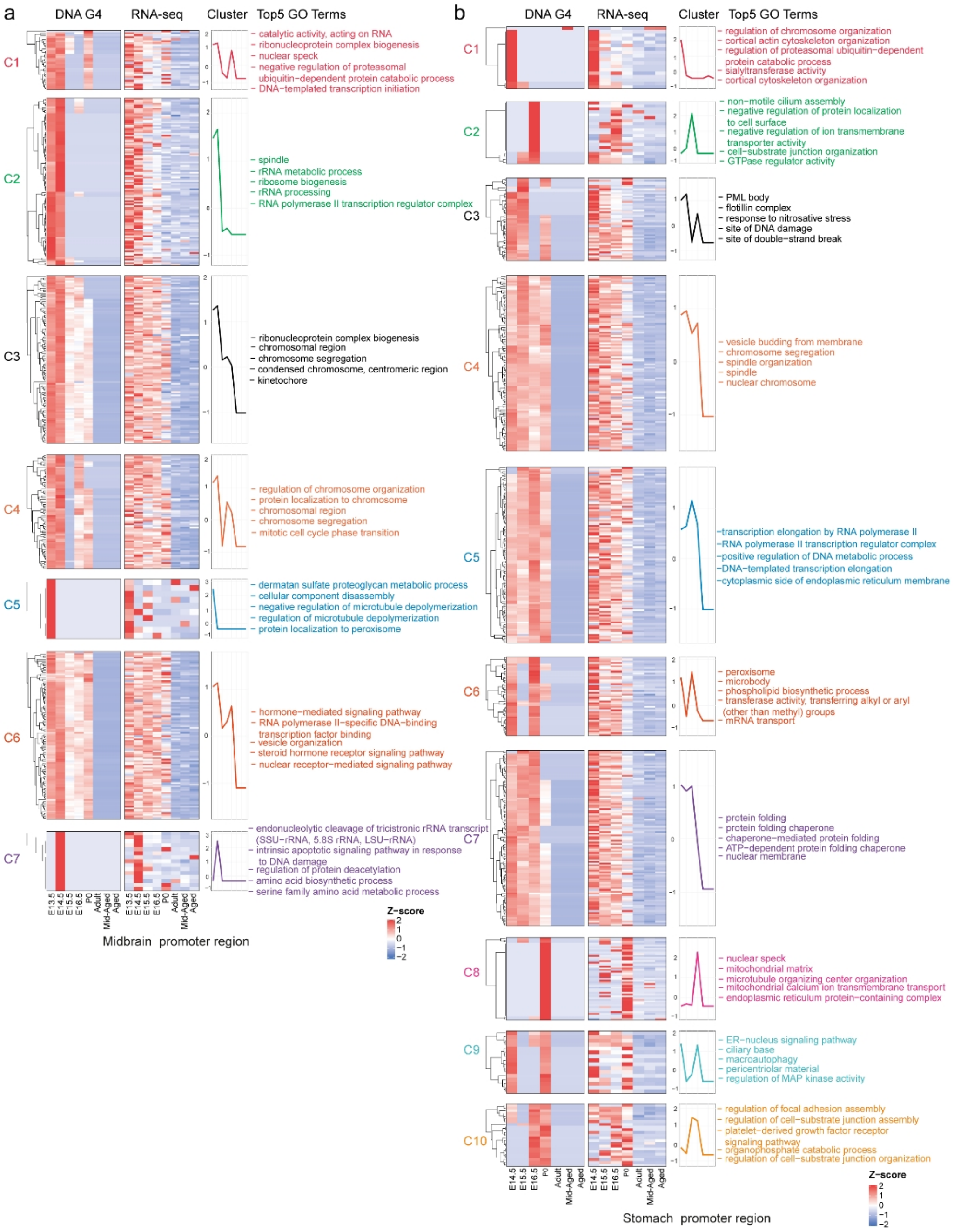


**Extended Data Fig. 18 Mfuzz clustering and GO enrichment of genes co-detected by DNA G4 CUT&Tag and RNA-seq in developing tissues across developmental stages.**

**a**, Heatmaps of genes shared by DNA G4 CUT&Tag and RNA-seq across different developmental stages of midbrain along with the top 5 GO Terms in promoter.

**b**, Heatmaps of genes shared by DNA G4 CUT&Tag and RNA-seq across different developmental stages of stomach along with the top 5 GO Terms in promoter.

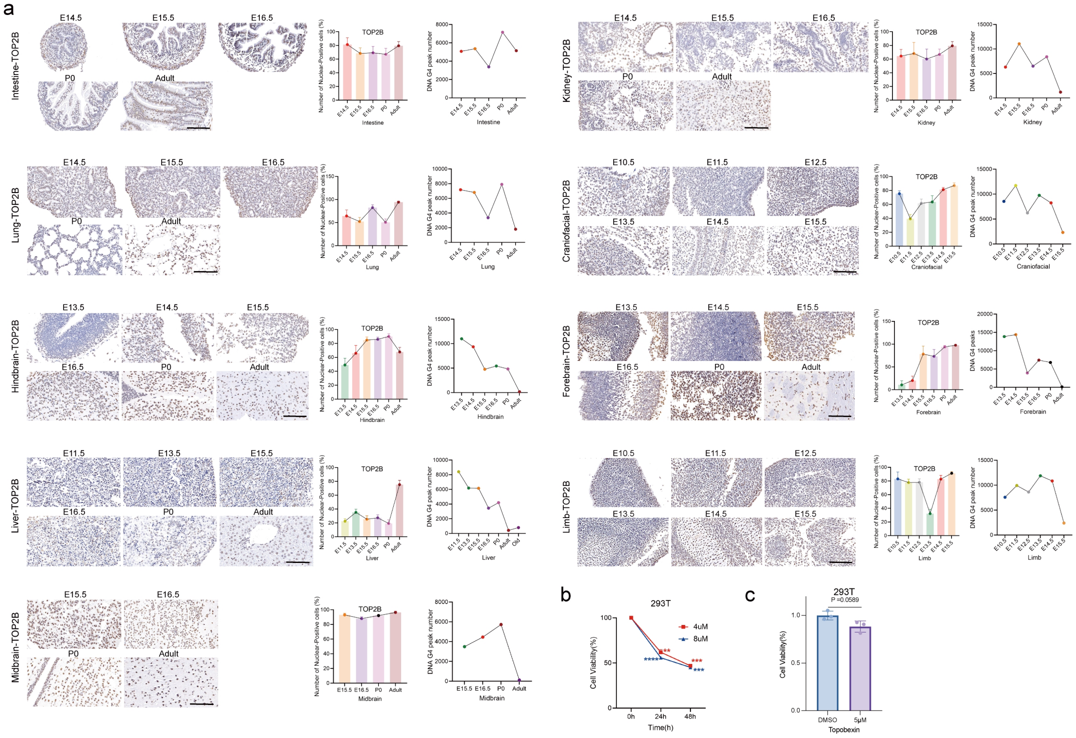


**Extended Data Fig. 19 TOP2B may contribute to the remodeling of DNA G4 structures.**

**a**, Immunohistochemical analysis of mouse tissues stained for Topoisomerase 2B (scale bars, 100 μm) and quantification of nuclear TOP2B-positive cells and DNA G4 CUT&Tag peak numbers in nine mouse tissues across development.

**b,** Cell viability of HEK293T cells after treatment with Topobexin (4 or 8 μM) for 24 or 48 h; 0 h served as the baseline. Data are presented as mean ± SD from three independent experiments ($n = 3$). Two-way ANOVA followed by Šídák’s multiple comparisons test was used to compare each time point with 0 h within each concentration. $**P < 0.01$, $***P < 0.001$, and $****P < 0.0001$ versus 0 h.

**c**, CCK-8 analysis of relative cell viability in HEK293T cells treated with DMSO or 5 μM Topobexin for 6 h. Data are presented as mean ± SD; $n = 3$ independent biological replicates. Statistical significance was assessed using a two-tailed unpaired Student’s t-test; $P = 0.0589$.

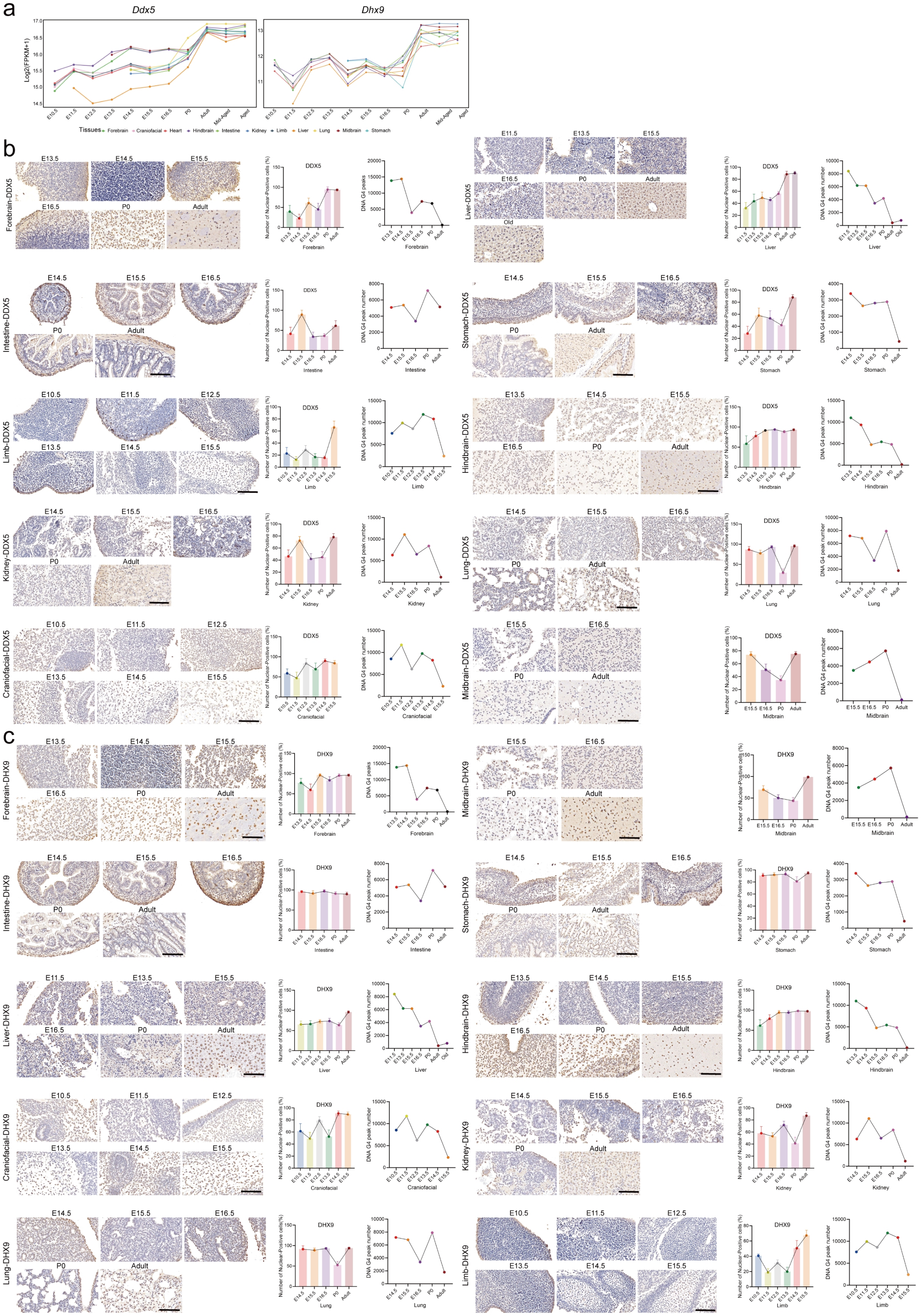

a
Ddx5
Dhx9
Log2(FPKM+1)
17.0 16.5 16.0 15.5 15.0 14.5
13 12 11
E10.5 E11.5 E12.5 E13.5 E14.5 E15.5 E16.5 P0 Adult Mid-Aged Aged
E10.5 E11.5 E12.5 E13.5 E14.5 E15.5 E16.5 P0 Adult Mid-Aged Aged
Tissues Forebrain Craniofacial Heart Hindbrain Intestine Kidney Limb Liver Lung Midbrain Stomach
b
Forebrain-DDX5
E13.5 E14.5 E15.5 E16.5 P0 Adult
DDX5
Number of Nuclear-Positive cells (%)
0 50 100 150
E13.5 E14.5 E15.5 E16.5 P0 Adult
Forebrain
DNA G4 peaks
0 5000 10000 15000 20000
E13.5 E14.5 E15.5 E16.5 P0 Adult
Forebrain
Liver-DDX5
E11.5 E13.5 E15.5 E16.5 P0 Adult Old
DDX5
Number of Nuclear-Positive cells (%)
0 20 40 60 80 100
E11.5 E13.5 E15.5 E16.5 P0 Adult Old
Liver
DNA G4 peak number
0 2000 4000 6000 8000 10000
E11.5 E13.5 E15.5 E16.5 P0 Adult Old
Liver
Intestine-DDX5
E14.5 E15.5 E16.5 P0 Adult
DDX5
Number of Nuclear-Positive cells (%)
0 50 100 150
E14.5 E15.5 E16.5 P0 Adult
Intestine
DNA G4 peak number
0 2000 4000 6000 8000
E14.5 E15.5 E16.5 P0 Adult
Intestine
Stomach-DDX5
E14.5 E15.5 E16.5 P0 Adult
DDX5
Number of Nuclear-Positive cells (%)
0 20 40 60 80 100
E14.5 E15.5 E16.5 P0 Adult
Stomach
DNA G4 peak number
0 1000 2000 3000 4000
E14.5 E15.5 E16.5 P0 Adult
Stomach
Limb-DDX5
E10.5 E11.5 E12.5 E13.5 E14.5 E15.5
DDX5
Number of Nuclear-Positive cells (%)
0 20 40 60 80 100
E10.5 E11.5 E12.5 E13.5 E14.5 E15.5
Limb
DNA G4 peak number
0 5000 10000 15000
E10.5 E11.5 E12.5 E13.5 E14.5 E15.5
Limb
Hindbrain-DDX5
E13.5 E14.5 E15.5 E16.5 P0 Adult
DDX5
Number of Nuclear-Positive cells (%)
0 50 100 150
E13.5 E14.5 E15.5 E16.5 P0 Adult
Hindbrain
DNA G4 peak number
0 5000 10000 15000
E13.5 E14.5 E15.5 E16.5 P0 Adult
Hindbrain
Kidney-DDX5
E14.5 E15.5 E16.5 P0 Adult
DDX5
Number of Nuclear-Positive cells (%)
0 20 40 60 80 100
E14.5 E15.5 E16.5 P0 Adult
Kidney
DNA G4 peak number
0 5000 10000 15000
E14.5 E15.5 E16.5 P0 Adult
Kidney
Lung-DDX5
E14.5 E15.5 E16.5 P0 Adult
DDX5
Number of Nuclear-Positive cells (%)
0 50 100 150
E14.5 E15.5 E16.5 P0 Adult
Lung
DNA G4 peak number
0 2000 4000 6000 8000 10000
E14.5 E15.5 E16.5 P0 Adult
Lung
Craniofacial-DDX5
E10.5 E11.5 E12.5 E13.5 E14.5 E15.5
DDX5
Number of Nuclear-Positive cells (%)
0 50 100 150
E10.5 E11.5 E12.5 E13.5 E14.5 E15.5
Craniofacial
DNA G4 peak number
0 5000 10000 15000
E10.5 E11.5 E12.5 E13.5 E14.5 E15.5
Craniofacial
Midbrain-DDX5
E15.5 E16.5 P0 Adult
DDX5
Number of Nuclear-Positive cells (%)
0 20 40 60 80 100
E15.5 E16.5 P0 Adult
Midbrain
DNA G4 peak number
0 2000 4000 6000 8000
E15.5 E16.5 P0 Adult
Midbrain
c
Forebrain-DHX9
E13.5 E14.5 E15.5 E16.5 P0 Adult
DHX9
Number of Nuclear-Positive cells (%)
0 50 100 150
E13.5 E14.5 E15.5 E16.5 P0 Adult
Forebrain
DNA G4 peaks
0 5000 10000 15000 20000
E13.5 E14.5 E15.5 E16.5 P0 Adult
Forebrain
Midbrain-DHX9
E15.5 E16.5 P0 Adult
DHX9
Number of Nuclear-Positive cells (%)
0 50 100 150
E15.5 E16.5 P0 Adult
Midbrain
DNA G4 peak number
0 2000 4000 6000 8000
E15.5 E16.5 P0 Adult
Midbrain
Intestine-DHX9
E14.5 E15.5 E16.5 P0 Adult
DHX9
Number of Nuclear-Positive cells (%)
0 50 100 150
E14.5 E15.5 E16.5 P0 Adult
Intestine
DNA G4 peak number
0 2000 4000 6000 8000
E14.5 E15.5 E16.5 P0 Adult
Intestine
Stomach-DHX9
E14.5 E15.5 E16.5 P0 Adult
DHX9
Number of Nuclear-Positive cells (%)
0 20 40 60 80 100
E14.5 E15.5 E16.5 P0 Adult
Stomach
DNA G4 peak number
0 1000 2000 3000 4000
E14.5 E15.5 E16.5 P0 Adult
Stomach
Liver-DHX9
E11.5 E13.5 E15.5 E16.5 P0 Adult
DHX9
Number of Nuclear-Positive cells (%)
0 50 100 150
E11.5 E13.5 E15.5 E16.5 P0 Adult
Liver
DNA G4 peak number
0 2000 4000 6000 8000 10000
E11.5 E13.5 E15.5 E16.5 P0 Adult Old
Liver
Hindbrain-DHX9
E13.5 E14.5 E15.5 E16.5 P0 Adult
DHX9
Number of Nuclear-Positive cells (%)
0 50 100 150
E13.5 E14.5 E15.5 E16.5 P0 Adult
Hindbrain
DNA G4 peak number
0 5000 10000 15000
E13.5 E14.5 E15.5 E16.5 P0 Adult
Hindbrain
Craniofacial-DHX9
E10.5 E11.5 E12.5 E13.5 E14.5 E15.5
DHX9
Number of Nuclear-Positive cells (%)
0 20 40 60 80 100
E10.5 E11.5 E12.5 E13.5 E14.5 E15.5
Craniofacial
DNA G4 peak number
0 5000 10000 15000
E10.5 E11.5 E12.5 E13.5 E14.5 E15.5
Craniofacial
Kidney-DHX9
E14.5 E15.5 E16.5 P0 Adult
DHX9
Number of Nuclear-Positive cells (%)
0 20 40 60 80 100
E14.5 E15.5 E16.5 P0 Adult
Kidney
DNA G4 peak number
0 5000 10000 15000
E14.5 E15.5 E16.5 P0 Adult
Kidney
Lung-DHX9
E14.5 E15.5 E16.5 P0 Adult
DHX9
Number of Nuclear-Positive cells(%)
0 50 100 150
E14.5 E15.5 E16.5 P0 Adult
Lung
DNA G4 peak number
0 2000 4000 6000 8000 10000
E14.5 E15.5 E16.5 P0 Adult
Lung
Limb-DHX9
E10.5 E11.5 E12.5 E13.5 E14.5 E15.5
DHX9
Number of Nuclear-Positive cells (%)
0 20 40 60 80
E10.5 E11.5 E12.5 E13.5 E14.5 E15.5
Limb
DNA G4 peak number
0 5000 10000 15000
E10.5 E11.5 E12.5 E13.5 E14.5 E15.5
Limb

**Extended Data Fig. 20 DDX5 and DHX9 may contribute to the remodeling of DNA G4 structures.**

**a,** Expression level changes of *Ddx5* and *Dhx9* genes across different developmental stages in various mouse tissues.

**b,** Immunohistochemical analysis of mouse tissues stained for DDX5 (scale bars, 100 μm) and quantification of nuclear DDX5-positive cells and DNA G4 CUT&Tag peak numbers in ten mouse tissues across development.

**c,** Immunohistochemical analysis of mouse tissues stained for DHX9 (scale bars, 100 μm) and quantification of nuclear DHX9-positive cells and DNA G4 CUT&Tag peak numbers in ten mouse tissues across development.
